# Defining spinal cord injury at single cell spatial resolution in mice and humans

**DOI:** 10.64898/2026.12.07.771879

**Authors:** Emily R Burnside, Yeliz Demirci, Koen Rademaker, Liying Jin, Chang Lu, Robert Petryszak, Kenny Roberts, Elizabeth Tuck, Zoi Katsirea, Adam Velenosi, Brian K Kwon, Rodrigo Kazu Siqueira, Sina Stern, Oliver Gould, Jimmy Tsz Hang Lee, Martin Prete, Julio Saez-Rodriguez, Jovan Tanevski, Frank Bradke, Omer Ali Bayraktar

**Author notes:** Correspondence (F.B.), (O.A.B.). equal contribution (Emily R Burnside, Yeliz Demirci, Koen Rademaker).

## Abstract

Spinal cord injury (SCI) triggers diverse cellular responses culminating in persistent pathology and scar formation. How these responses assemble into evolving multicellular tissue microenvironments remains poorly understood. To define their spatiotemporal organisation, we integrated mouse single-cell/nucleus RNA-sequencing datasets with transcriptome-wide and single cell-resolution spatial profiling across injury progression, alongside spatial profiling of human SCI. In mice, we identified an early interferon-responsive astrocyte population preceding canonical reactive astrogliosis, spatially stratified myeloid populations and distal immune microdomains, as well as a temporal shift from a myofibroblast-rich fibrotic core to a basement-membrane-associated stromal environment. Pharmacological perturbation by epothilone B altered fibroblast abundance and spatial neighbourhoods. Human SCI revealed both shared and divergent features of tissue organisation and fibroblast remodelling across species. Together, our cross-species atlas and interactive data portal provide a resource defining the evolving multicellular architecture of SCI at single cell spatial resolution, to identify processes and molecular targets to redirect repair.

## Introduction

Spinal cord injury (SCI) permanently disrupts neural circuitry. The injury site impedes axon regeneration causing irreversible loss of sensorimotor function and widespread autonomic and multi-organ dysfunction^1,2^. Neural repair is constrained by both the limited intrinsic regenerative capacity of mature CNS neurons and growth-inhibitory features of the injured tissue environment^3–6^. Progress towards effective therapies is hindered by our incomplete understanding of the diverse cellular and molecular responses and their interaction within injured tissue across space and time. Resolving the multicellular architecture of SCI at high resolution across space and time will therefore help identify the processes that prevent repair.

SCI triggers haemorrhage, cell death, and a rapid wound response involving reactive gliosis and fibrotic scarring, inflammation, vascular remodelling, and deposition of extracellular matrix (ECM)^7^. In contrast to regenerative tissues, these responses do not resolve in a manner that restores normal architecture or function. Instead, the injured spinal cord progresses towards chronic inflammation, fibrosis, and scar formation, generating a tissue environment that is incompatible with axon regeneration^8^. These processes do not arise from isolated cell types. Rather, neural, immune, vascular, and stromal populations interact dynamically across space and time to shape the evolving lesion. Deciphering these interactions may therefore reveal how to redirect the injury milieu towards an environment more permissive for axon regeneration.

Recent studies have provided a foundation for describing SCI spatial architecture^9–12^. However several key limitations remain. First, the growing body of single-cell (sc) and single nucleus (sn) SCI transcriptomics datasets are yet to converge on a consensus reference, leaving associated cell types and states fragmented across studies. Second, injury progression still needs to be resolved at single-cell spatial resolution across injury progression. In particular, imaging-based spatial transcriptomics still needs to systematically map fine-grained injury-associated cell states throughout this process. Finally, comparable human data are still lacking. Consequently, how distinct cell states assemble into multicellular environments within the evolving lesion remains largely undefined.

Here, we define the spatiotemporal architecture of SCI by combining a unified mouse sc/sn RNA-sequencing reference atlas with transcriptome-wide and single-cell-resolution spatial transcriptomic (ST) profiling. We identified an early interferon-responsive astrocyte border that precedes canonical reactive astrogliosis, a metabolically stratified myeloid architecture surrounding the lesion core, and distal interferon-rich immune microdomains containing antigen-presenting and adaptive immune cells. At the lesion epicentre, we showed that scar maturation involves a temporally ordered transition between distinct multicellular stromal tissue microenvironments (TMs), coordinating changes in ECM programs, fibroblast states, myeloid composition, and vascular organisation. Single-cell spatial profiling of human post-mortem SCI further resolved white-matter, lesion-border, epicentre, and stromal TMs, revealing both conserved principles of tissue organisation and features specific to human pathology. We provide an interactive web portal for user-friendly access and interactive navigation of our single cell and spatial data, allowing users to query genes, cell types, cell states, TMs, time points and species. Together, our integrated cross-species atlas and the data portal provide a resource for investigating SCI biology and identifying candidate targets to redirect tissue repair.

## Results

### An integrated single-cell atlas of SCI

To resolve cellular states underlying SCI and enable a spatiotemporal analysis, we generated an integrated single cell / nucleus RNA-Sequencing (sc/snRNA-seq) atlas comprising 6 mouse datasets. Specifically, we combined healthy adult spinal cord sc/snRNA-seq data^13,14^ with data from 1, 2, 3, 7, 10, 21, 28 and 90 days post injury (dpi)^15–18^ (**Figure 1A**). We applied harmonised data processing and quality control workflows, and accounted for study and batch variation using scVI^19^. The integrated SCI atlas comprised 167,493 cells (**Methods**, **Figures 1A & Table S1**).

**Figure 1.**
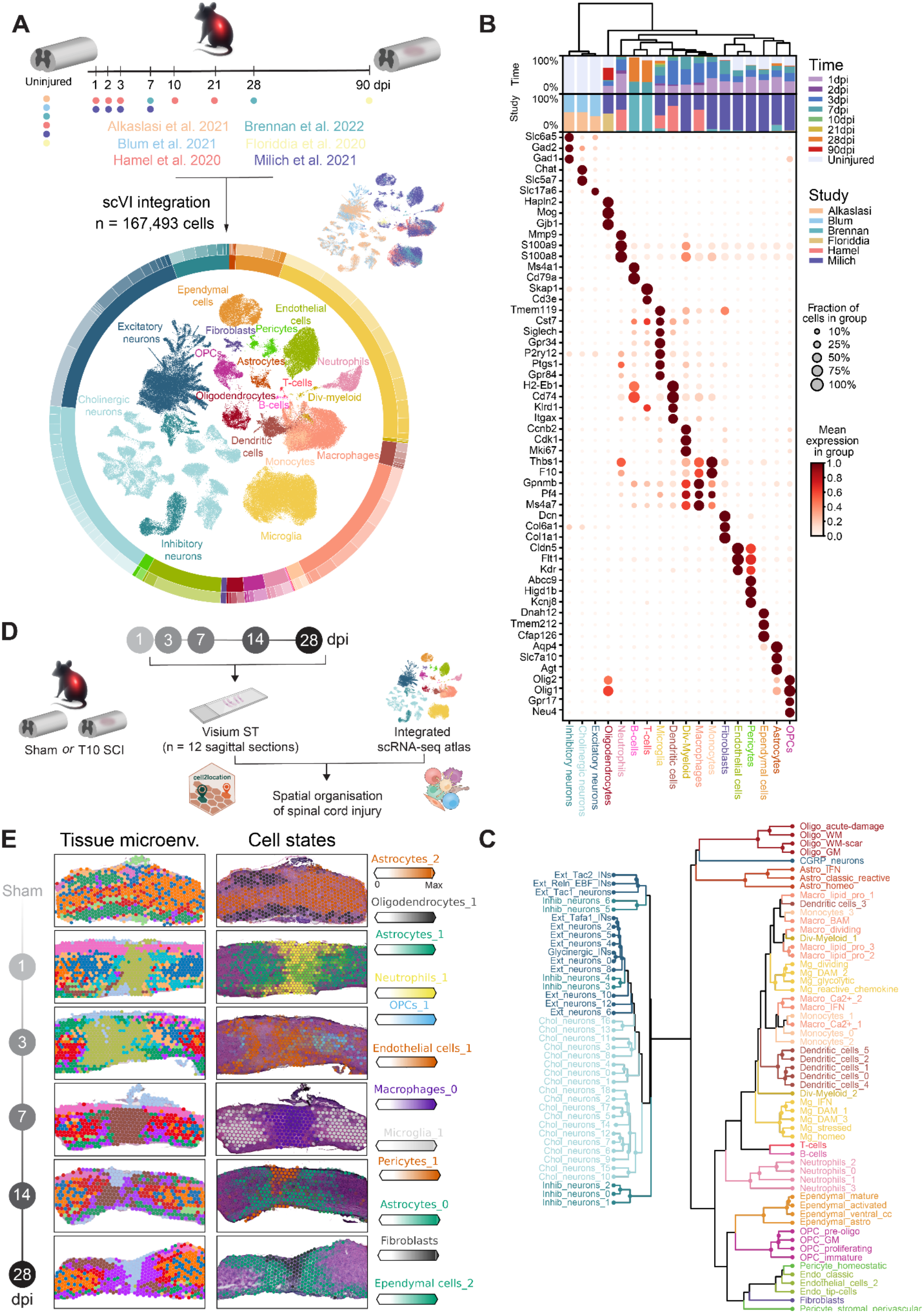
Integrated single cell and sequencing-based spatial transcriptomic atlas of SCI. A. (Top) Schematic summarising study and timepoint composition prior to scVI for the integrated mouse spinal cord injury atlas. (Bottom) Uniform Manifold Approximation and Projection (UMAP) embedding of integrated atlas, coloured by coarse cell types. B. Dot plot showing variance-scaled and log-transformed marker gene expression (y-axis) of integrated atlas coarse cell types (x-axis), with study and timepoint composition summarised in dendrogram above. C. Hierarchical clustering of integrated atlas granular cell types in the integrated atlas, shown as a dendrogram split between neuronal (left) and glial, immune and vasculature cells (right). D. Schematic of experimental workflow for Visium and spatial deconvolution using cell2location. E. Cell2location deconvolution spatially resolves mouse SCI tissue microenvironments (left panel, colours, legend **Figure S3B**) and cell states (right panel, colours show abundances).

To annotate broad cell types in the integrated SCI atlas we first applied ScanVI^20^ to transfer coarse-grained cell type labels from reference studies (**Methods**) and manually revised these annotations based on canonical marker genes. This yielded 18 coarse-grained cell types spanning all neural, immune and stromal cell populations involved in SCI pathology: excitatory neurons (*Slc17a6)*, inhibitory neurons (*Slc6a5*, *Gad1*), cholinergic neurons (*Chat*, *Slc5a7*), pericytes (*Abcc9*, *Kcnj8*), endothelial cells (*Cldn5*, *Flt1*), fibroblasts (*Col1a1*, *Dcn*), oligodendrocytes (*Hapln2*, *Mog*), oligodendrocyte precursor cells (OPCs) (*Gpr17*, *Neu4*), neutrophils (*Mmp9, S100a8*, *S100a9*), B-cells (*Ms4a1*, *Cd79a*), T-cells (*Cd3e*, *Skap1*), monocytes (*Thbs1*, *F10*), macrophages (*Ms4a7, Pf4*), dividing myeloid cells (*Thbs1*, *F10*, *Mki67*), microglia (*Tmem119*, *P2ry12)*, dendritic cells (*H2-Eb1*, *Cd74*), ependymal cells (*Dnah12*, *Cfap126*) and astrocytes (*Aqp4*, *Slc7a10*) (**Figure 1B**). While most neurons in our atlas originate from the healthy spinal cord, the majority of other cell types span multiple SCI datasets and timepoints (**Figures 1B & S1**), providing a harmonised cell type reference for SCI.

To annotate fine-grained cellular states, we independently subclustered each coarse cell type across different resolutions using Clustree^21^ (**Methods**). This identified 96 fine-grained cellular states enriched for distinct transcriptomic signatures and putative biological functions (**Figure 1C, Table S1, Table S2**) described below.

Beyond known marker genes, our annotation leveraged genetic lineage tracing performed in one study^15^ to annotate infiltrating versus resident myeloid cells where a Cx3cr1-RFP tamoxifen pulse-chase approach is used to label long-lived CNS resident microglia. In our integrated atlas, consistently, RFP^+^ cells from Hamel *et al* are annotated as microglia whereas RFP^-^ cells are distributed across our macrophage cell states (**Figure S2**). Thus, our integrated atlas provides the molecular and cellular framework for spatiotemporal analysis of SCI.

### Transcriptome-wide coarse spatial map of SCI

To resolve SCI spatial architecture, we initially applied an unbiased discovery approach using the transcriptome-wide Visium ST technology (10X Genomics) with 55 µm coarse spatial resolution. Using a moderate SCI model, mice received a thoracic (T) level 10 spinal contusion injury, or sham (laminectomy only). We profiled sagittal spinal cord tissue sections from 1, 3, 7, 14 and 28 dpi as well as sham animals (n=2 animals per timepoint and 12 sections total, resulting in 20,431 spatial RNA-seq profiles) (**Figure. 1D, Table S3**). To resolve cellular states *in situ,* we leveraged computational integration of our SCI Visium dataset with our sc/snRNAseq atlas via cell2location spatial deconvolution^22^.

We tested whether this analysis recapitulated hallmark features of SCI spatiotemporal pathology. Indeed, we found characteristic cellular features including early neutrophil infiltration to the lesion epicentre, reactive astrocytes in surrounding tissue, vascular remodelling and the subsequent expansion of macrophage and stromal-associated populations into a chronic core (**Figure 1E**). Spatial clustering of these cell types revealed their organisation into tissue regions that correspond to known healthy and injured spinal cord anatomical compartments such as the grey matter laminae and the acute versus chronic lesion epicentre (**Figure 1E & S3**). Hence, these observations match the established sequence of acute inflammation, secondary tissue damage, and later scar maturation previously described in experimental SCI^7^.

Taken together, we generated a fine-grained integrated SCI atlas spanning multiple timepoints up to 90 dpi, providing a unifying consensus of neuronal and immune cell states across multiple studies. This provided a foundation for detailed analysis of glial, stromal and myeloid cell states and their influence on tissue architecture, at single-cell spatial resolution.

### SCI architecture at single-cell spatial resolution

To resolve SCI architecture at single-cell spatial resolution, we used our transcriptome-wide sc/snRNA-seq and Visium datasets to design a targeted 480-gene Xenium panel for imaging-based *in situ* profiling. This panel included markers of fine-grained cell states defined in our scRNA-seq atlas, with emphasis on states that distinguished injury-associated spatial TMs (**Figure 1E** ) together with ligand-receptor genes predicted by LIANA^23^ and MISTy^24^ that putatively mediate communication between SCI cell states (**Figure 2A**, **S4,5**, **Methods, Table S4, Table S5)**.

**Figure 2.**
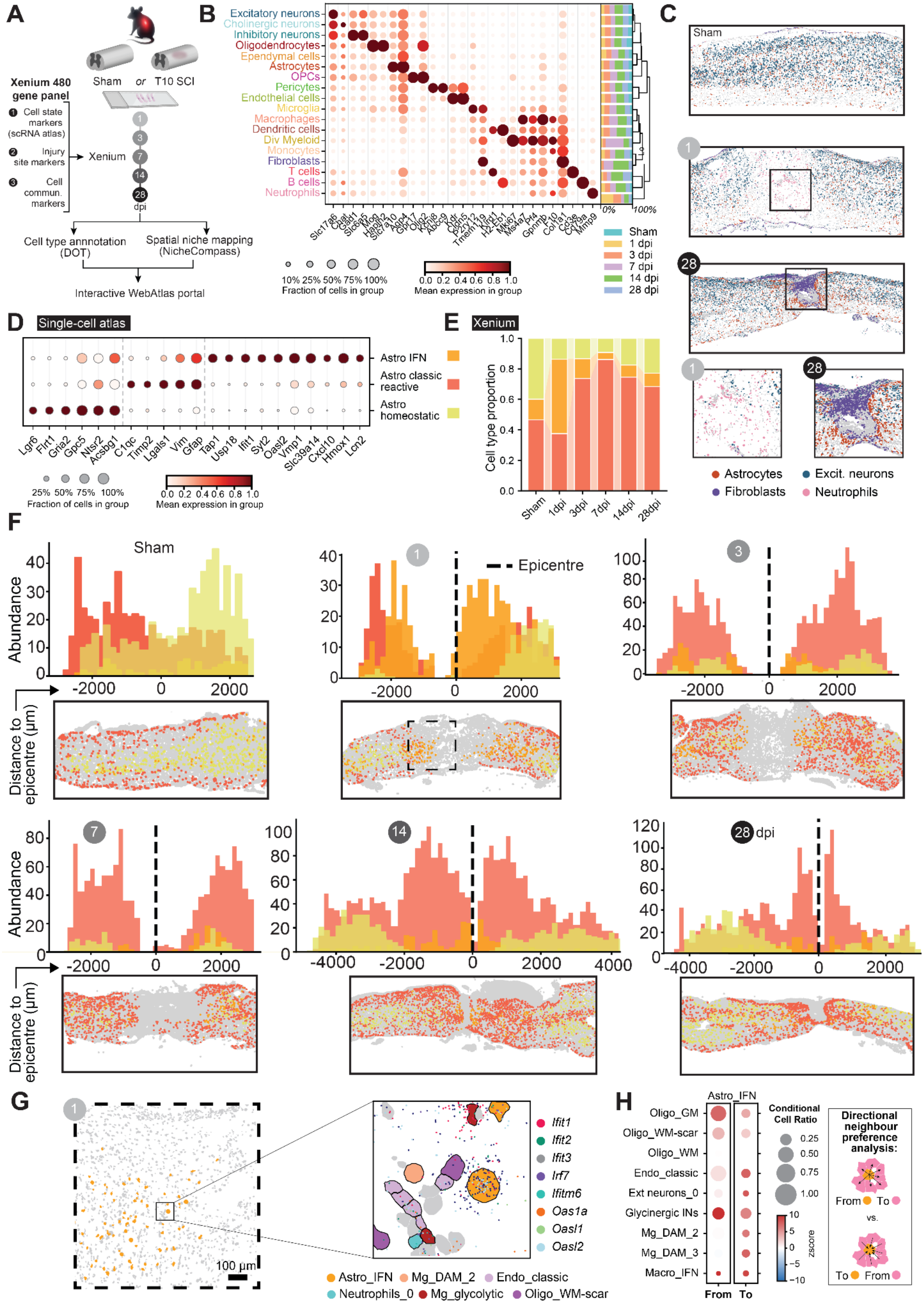
Single cell spatial atlas of SCI reveals interferon astrocytes remerge at injury borders before canonical reactive astrocytes. A. Schematic for Xenium 480-plex panel design, data generation and computational analysis for the mouse T10 contusion model. B. Dot plot showing variance-scaled and log-transformed marker gene expression (x-axis) of mouse Xenium atlas coarse cell types (y-axis), with timepoint composition summarised in dendrogram. C. Single cell spatial map of astrocytes, excitatory neurons, fibroblast and neutrophils in sham and 1,28 days post-injury (dpi) sections. Detailed view of lesion epicentre cells at 1,28 dpi (insets). Other cells coloured grey. D. Dot plot showing variance-scaled and log-transformed marker gene expression (x-axis) in the mouse integrated sc/snRNA-seq atlas across granular astrocyte states (y-axis). E. Granular astrocyte state proportions summarised across biological replicates per timepoint in Xenium. F. Histograms showing abundance of astrocyte states across sagittal tissue sections relative to lesion epicentre. G. Interferon gene expression and fine-grained cell states in boxed areas at 1 dpi in (F). Interferon genes at single cell and transcript resolution (inset). H. Dot plot showing COZI neighbour preference Z-scores from and to Astro_IFN cells at 1 dpi (replicate 1dpi-C), size scaled by conditional cell ratio (CCR). CCR is a proportional metric for number of source cells with minimally 1 neighbouring target cell, higher values indicate widespread infiltration of cell type pairs. Top significant partner cell types are shown. Z-scores are clipped at 10 to reduce outliers. (Right) Schematic of directionality in COZI analysis, "From-To" corresponds to "From Astro_IFN".

We profiled mouse spinal cords from the time points used in our Visium data set: 1,3,7,14 and 28 dpi as well as sham conditions (n=3 animals per timepoint; 18 sections). Single cells were segmented with combined cell interior, membrane and nucleus staining, then processed with standard quality control workflows to yield 478,231 cells for downstream analysis (**Figures 2A, S6,7, Methods, Table S6)**. To annotate cell states in Xenium data, we applied label transfer from our integrated scRNA-seq atlas using DOT^25^.

Canonical markers distinguished the major cell types in the Xenium data (**Figure 2B**) and their spatial distribution recapitulated established SCI architecture, including an early neutrophil enriched epicentre at 1 dpi that evolved into a fibroblast-enriched lesion core bordered by glial populations (**Figure 2C**). Beyond these broad features, single-cell spatial mapping resolved distinct injury-associated cell states *in situ* that we examined below.

Together, our integrated transcriptomic and spatial datasets resolve the cell state and tissue organisation across SCI progression at single-cell resolution *in situ*. Our integrated sc/snRNA-seq and ST datasets presented here and the associated cell state and TM analysis results below can be interactively navigated via a user-friendly data portal based on Viv^26^ at: https://www.sciatlas.org/.

### Interferon astrocytes emerge before canonical reactive astrocytes to injury borders

We first examined astrocyte heterogeneity across SCI. Our scRNA-seq atlas resolved 3 astrocyte states. Homeostatic astrocytes (Astro_homeo) expressed synaptic and adhesion associated genes, including *Gria2* and *Gpc5* and showed low expression of canonical reactive markers such as *Gfap*, *Vim*, and *Serpina3n*^27^ (**Figures 2D, S8C**). Classical reactive astrocytes (Astro_classic_reactive) instead expressed high levels of these astrogliosis-associated genes^27^. A third state, Astro_IFN, co-expressed reactive markers with a prominent interferon-response program comprising *Ifit1*, *Ift3*, *Oasl1*, *Usp18*, *Isg15* and *Gbp2*^28^ (**Figure S8C**). This program resembled the interferon-responsive reactive astrocyte signature previously associated with brain inflammation and periods of synaptic plasticity^29,30^.

We used Xenium to survey the spatiotemporal distribution of these states. In sham spinal cord, Astro_homeo and Astro_classic_reactive preferentially occupied grey matter (GM) and white matter (WM), respectively, consistent with the greater basal expression of reactive genes by WM astrocytes observed in the brain^31,32^. Following injury, Astro_classic_reactive cells increased from 3 dpi and accumulated at the lesion border, consistent with the established role of reactive astrocytes in containing lesion expansion and forming the glial interface^27,33^ (**Figures 2E,F**). We also noted that, while these canonical reactive astrocytes were found in close proximity of the lesion epicentre at 28 dpi, they were positioned distal to the injury site at earlier timepoints, 3 and 7 dpi (**Figure 2F**).

Astro_IFN cells followed a distinct spatiotemporal trajectory. Quantification relative to the lesion epicentre showed that they already occupied the lesion border at 1 dpi, before the arrival of Astro_classic_reactive cells (**Figures 2E,F,G**). Their interferon-responsive identity was confirmed *in situ* by expression of *Ifit*-, *Irf*- and *Oas*-family genes (**Figure 2G**). Thus, the astrocytic border response begins with a transient interferon-associated state that precedes canonical reactive astrogliosis.

To define the tissue environment context of Astro_IFN cells, we performed directional neighbour preference analysis using COZI^34^. Astro_IFN cells preferentially neighboured IFN-responsive macrophages (Macro_IFN) and scar associated oligodendrocytes (Oligo_WM-scar) (**Figures 2H, left, S8**). Conversely, astro_IFN cells were preferred neighbours of two damage-associated microglial (DAM) states (Mg_DAM_2 and Mg_DAM_3), Macro_IFN cells and classical vascular endothelial cells (**Figures 2H, S8)**. These associations place Astro_IFN cells within an organised glial-myeloid-vascular microenvironment at the acute lesion margin. Together, these findings identify an interferon-responsive astrocyte population in acute traumatic SCI. Its transient localisation to the lesion border before classical reactive astrocytes reveals an early phase of astrocyte organisation at the injured tissue interface.

### Oligodendrocyte and ependymal cells diversify at the injury environment

We then surveyed the spatial patterning of other glial cell states. In sham tissue, oligodendrocyte states segregated between GM and WM. Following injury one WM-associated subtype acquired a scar-associated distribution and expressed high levels of *C4b* (Oligo_WM_scar) (**Figure S9A**). This subtype was distinct from previously identified injury-responsive oligodendrocytes^16^ and resembled disease-associated oligodendrocytes in other CNS pathologies including Alzheimer’s disease, tauopathy and inflammatory demyelinating disease^35,36^. The most abundant OPC state was GM-associated (OPC_GM); this state increased approximately two-fold by 7 dpi. Both OPC_GM cells and a pre-oligodendrocyte state expressing *Mag*, *Mog* and highest expression of *Plp1* (OPC_pre-oligo) accumulated at lesion borders (**Figure S9B**).

The contribution of ependymal cells to the tissue response following SCI remains debated^37–40^. Intriguingly, we found that among four ependymal states in our atlas, a *Crym-*positive population with astrocytic features (Ependymal_astro) selectively localised to the lesion border, consistent with a state identified in one of the integrated datasets^17^. Another activated ependymal state was also identified as part of the scar which also expressed lateral central canal markers^40^. These data therefore resolve a subtype-specific ependymal association with the injured tissue interface, rather than a uniform response across ependymal cells (**Figure S9C**).

### Myeloid states form metabolically stratified lesion domains and distal immune microdomains

Single-cell studies have revealed extensive macrophage and microglial heterogeneity after SCI and defined the temporal dynamics of several injury associated states^15,17,18^. Histological studies have shown that phagocytic cells are corralled within the lesion core during wound compaction and that microglia form an interface between astrocyte and fibrotic scar regions^41,42^. However, the spatial organisation of transcriptionally defined neutrophil, macrophage and microglial states across lesion progression remains unresolved. We therefore used Xenium to define these myeloid states and determine whether distinct myeloid transcriptional programs occupy discrete spatial domains within the lesion.

Four neutrophil states (N0-N3) localised to the lesion epicentre and peaked at 1 dpi, consistent with the established kinetics of neutrophil infiltration^43^ (**Figure S10**). The dominant N0 state expressed canonical neutrophil markers together with *Cd101*, *Ptgs1*, *Abi3*, and *Siglecf*. N1 combined immature and antigen-presentation-associated markers, including *Cd177*, *Cxcr4*, and *Cd80*, with the degranulation genes *Mmp8* and *Mmp9*. N2 expressed genes associated with trafficking and membrane remodelling, including *Rab15*, *Tns3*, and *Nceh1*, whereas the low-abundance N3 state expressed mature effector genes such as *Camp*, *Ltf*, *Ifitm6*, *Serpinb1a*, and *Cybb* (**Fig S10**). Despite their transcriptional diversity, these states remained spatially intermixed within the acute inflammatory core (**Figure S10**), indicating that neutrophil diversification occurs without pronounced spatial segregation.

Macrophages resolved into eight states distinguished by transcriptional programs related to lipid-processing, calcium-binding, interferon-response, cellular proliferation and border-associated macrophage identity (**Figure 3A**). Three lipid-processing states expressed lysosomal and phagocytic genes, including *Gpnmb*, *Ctsd*, and *Cd63*. Macro_lipid_pro_1 was enriched for *Apoe*, *Trem2*, and *Hexb* (**Figure 3B**), consistent with a canonical lipid-phagocytic state^44^. Macro_lipid_pro_2 and 3 shared an *Spp1*/*Gpnmb*-associated disease program. Macro_lipid_pro_2 expressed *Creg1*, *Gpnmb*, *Syngr1*, and *Fabp5* (**Figure 3B),** resembling the persistent foam cell-like population previously identified in chronic SCI and other disease states^15,45–47^. Macro_lipid_pro_3 instead showed higher expression of *Lgals1*, *Calr*, *Nme1* (**Figure 3B**), and *Hmox1*, consistent with a distinct stress-adapted state. Two calcium-binding states expressed S100a-family genes and showed the strongest hypoxia- and glycolysis-associated signatures, including *Hif1a*, *Vegfa*, *Pkm*, and *Pgk1* (**Figure 3A**).

**Figure 3.**
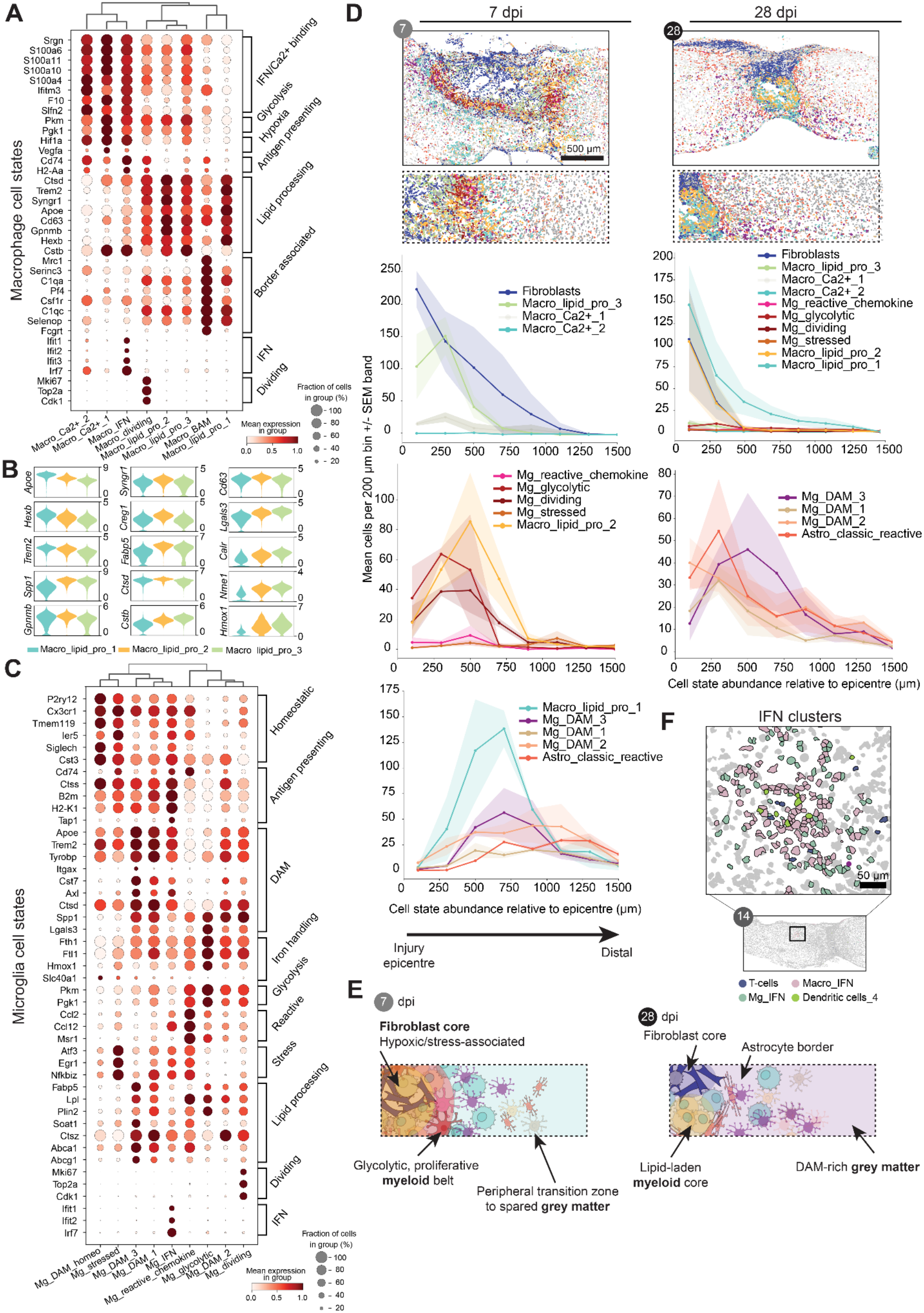
Spatiotemporal myeloid domains across SCI. A. Dot plot showing variance-scaled and log-transformed marker gene expression (y-axis) of mouse sc/snRNAseq granular macrophage cell states (x-axis). Functional characterisation (y-axis, annotation) includes interferon ("IFN") and/or Ca2+ binding, border associated macrophages ("BAM"), and lipid processing ("lipid_pro"). B. Violin plots showing sc/snRNAseq log-transformed counts for macrophage lipid processing genes. C. Gene expression (sc/snRNAseq) dot plot and dendrogram for granular microglia types highlight main functional states, including: homeostatic ("homeo"), damage associated microglia ("DAM"). D. Single cell spatial maps (top panels) and cell state abundances line plots along the injury epicentre-distal axis (bottom panels) of individual macrophage, microglia, fibroblast and astrocyte cell types at 7 dpi (left) and 28 dpi (right). Line plot of mean cell abundance in 200 µm bins along the injury epicentre-distal axis and standard error of mean (SEM) bands across biological replicates per timepoint. E. Schematic of lesion zonation for fibroblast core, myeloid and grey matter TMs from acute (7 dpi) to chronic (28 dpi) timepoints. F. Clusters of macrophage/microglia IFN cells alongside dendritic and T-cells distal to the lesion epicentre at single cell spatial resolution in 14 dpi section (inset).

Microglia resolved into nine states spanning homeostatic, stress-associated, chemokine-expressing, glycolytic, dividing, interferon-responsive, and damage-associated microglia (DAM)-like programs (**Figure 3C**). Homeostatic microglia expressed *P2ry12*, *Cx3cr1* and *Tmem119*, whereas stressed microglia retained homeostatic markers whilst upregulating *Atf3*, *Egr1*, and *Nfkbiz*. Additional states included reactive chemokine-expressing cells (*Ccl2*, *Ccl12*, *Msr1*), glycolytic cells (*Pkm*, *Pgk1*), dividing cells (*Mki67*, *Top2a*, *Cdk1*), IFN-responsive cells (*Ifit1*, *Ifit2*, *Irf7*) and three DAM-like populations expressing *Apoe*, *Trem2*, and *Tyrobp*^48^. Among these, Mg_DAM_3 showed the strongest DAM phenotype, with highest expression of *Apoe* and *Cst7* (**Figure 3C**).

We resolved these myeloid states in Xenium data (**Figure S10**) and examined their spatial organisation. At 7 dpi, these transcriptional states assembled into a layered myeloid architecture centred on an emerging fibroblast-rich core (**Figure 3D**). Hypoxia-associated calcium-binding macrophages (Macro_Ca2+) and the stress-adapted macrophages (Macro_lipid_pro_3) occupied the central domain within and around this core. They were surrounded by a dense belt of proliferating and glycolytic microglia, and the foam cell-like macrophages (*Fabp5*/*Gpnmb*-high Macro_lipid_pro_2). More peripherally, DAM-like microglia and the canonical lipid-phagocytic macrophages (Macro_lipid_pro_1) formed a broader transition zone toward preserved tissue. Thus, the early lesion-associated myeloid response was organised along a metabolic gradient, with a hypoxia-associated centre, a proliferative and glycolytic intermediate zone, and more lateral disease-associated and lipid-processing populations (**Figure 3F**).

This architecture changed as the lesion matured. By 28 dpi, the foam cell-like Macro_lipid_pro_2 dominated the chronic core and intermingled with *Apoe*/*Trem2*-positive Macro_lipid_pro_1 cells whereas hypoxia-associated Ca2+-binding macrophages were largely excluded from this compartment (**Figure 3D**). These data locate the persistent *Fabp5*-expressing foam cell-like macrophages previously identified by scRNA-seq^15^ and show that they replace the hypoxia-associated populations prominent at 7 dpi. This is consistent with a metabolic transition of the lesion environment from acutely ischaemic to chronically lipid-loaded as the scar matures (**Figure 3D,F**).

In parallel, we identified recurrent interferon-rich immune microdomains positioned away from the lesion epicentre. These domains contained interferon-responsive macrophages and microglia, MHC-II-expressing dendritic cells, and low-abundance T-cells in close spatial proximity. Although interferon-responsive myeloid states have been identified transcriptionally after SCI^17,18^, their tissue organisation was previously unknown. Here, these populations formed discrete cellular assemblies that emerged by 7 dpi, persisted into chronic stages, and remained spatially segregated from the fibrotic scar. Their composition and location define an immune microenvironment distinct from the metabolically stratified innate response at the lesion core (**Figure 3E**) and the early astrocyte interferon response at the lesion site (**Figure 2**).

Together, these findings reveal two spatially separated modes of immune organisation after SCI: a transcriptionally-defined metabolically stratified myeloid architecture centred on the lesion epicentre and distal interferon-rich microdomains containing antigen-presenting and adaptive immune cells.

### Unsupervised identification of SCI tissue microenvironments

Given the fine-grained cellular zonation we uncovered above, we next asked whether the recurring spatial architecture of SCI could be defined in an unbiased manner. We therefore applied NicheCompass^49^ to infer healthy and injured spinal cord TMs in our Xenium data. NicheCompass uses a graph autoencoder architecture to quantitatively characterise TMs based on inferred interactions between spatially co-localised cells. Specifically, each TM is interpreted as spatially resolved cellular interaction programs derived from the expression of known receptor-ligands and downstream target genes across neighbouring cells, providing an interpretable and quantitative definition of tissue spatial organisation^49^.

This analysis revealed 13 spatiotemporally organised TMs across SCI (**Figure 4A**). These TMs had distinct cellular compositions (**Figure 4B**) and recurred across multiple biological replicates per timepoint (**Figure S6E**). Seven of these corresponded to normal spinal cord anatomy. GM laminae were distinguished as TMs with region-specific neuronal subtype composition and gene expression, which we annotated as *GM laminae I-II* (*Grp+* excitatory interneurons, *Npy+* inhibitory interneurons), *III-IV* (*Rora*+ excitatory interneurons, *Cck*+ excitatory interneurons), *V*, and *VI-IX* (motor neuron associated genes such as *Syt2)* (**Figures 4A, S6H**). GM and WM contained distinct oligodendrocyte and astrocyte subtypes as described above (**Figure S9**). The *central canal* TM was identified with single cell resolution enrichment of ependymal cells (**Figure 4B**). A small tissue region localised to the *GM-WM interface*.

**Figure 4.**
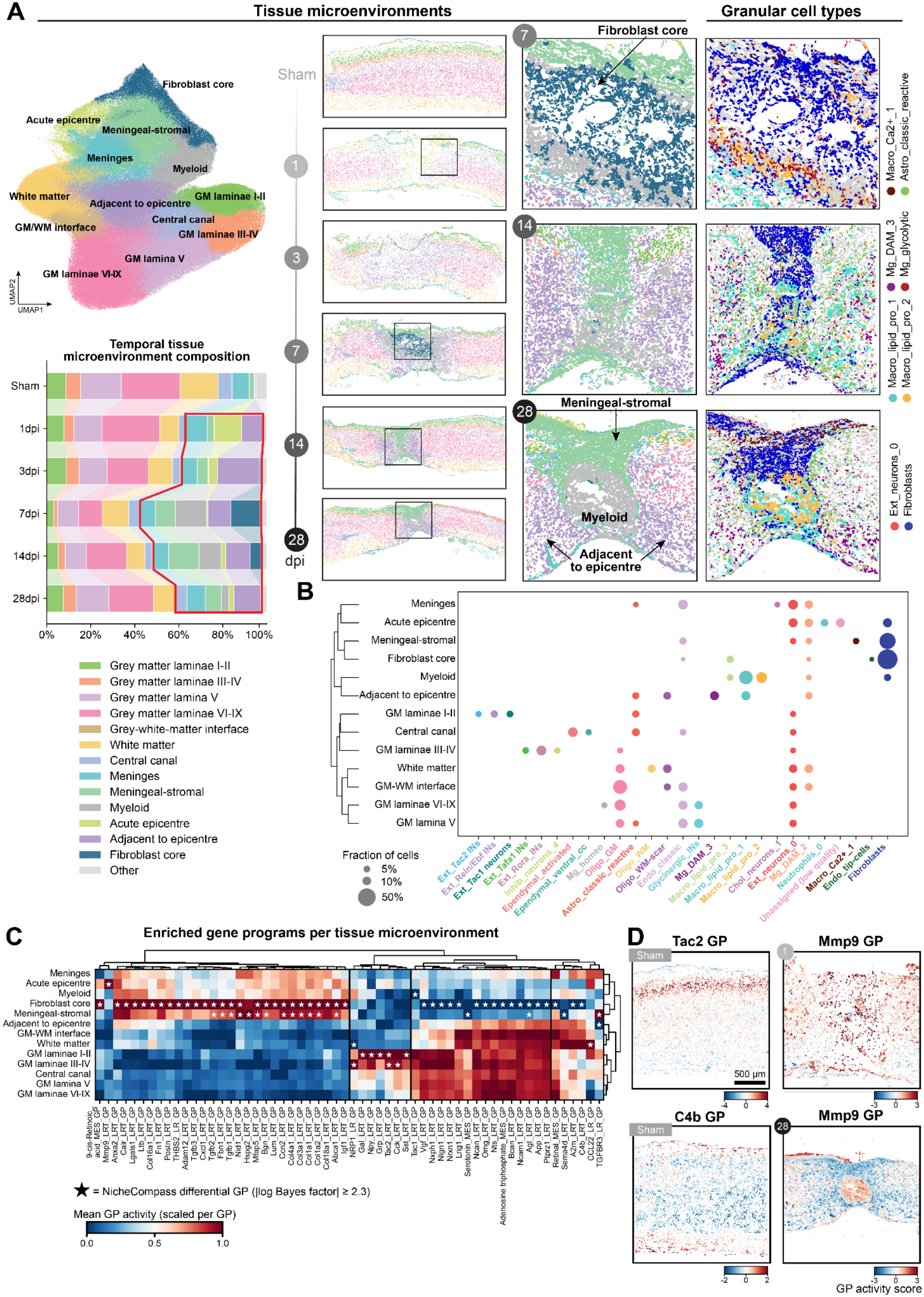
Spatiotemporal zonation of mouse SCI into lesion micro-environments defined by regional cellular signalling. A. (Top left) NicheCompass UMAP embedding representing 13 TMs. (Bottom left) Bar plot of relative TM composition across time from sham to 28 days post-injury (dpi) with injury-associated TMs highlighted in red. (Right) Single cell spatial maps of sagittal sections displaying TM composition across timepoints, and detailed views of TM and granular cell type composition in 7, 14, 28 dpi lesion epicentres (insets). B. Dot plot summarising the most abundant of granular cell types across TMs. Dot sizes indicate the percentage of cells within TM. C. Heatmap of NicheCompass GP activity scores indicating significant enrichment (significant at log Bayes factor ≥ 2.3, asterisks) across TMs. D. Spatial maps of signalling programs beyond lesion TMs: Tac2 neuronal signalling in sham dorsal grey matter laminae, C4b-associated signalling in sham white matter, and Mmp9 ECM remodelling signalling in enriched in 1 versus 28 dpi.

The remaining six were injury-associated (**Figure 4A,B**). Specifically, two TMs localised to the meninges in sham tissue but diverged after injury, forming the *meninges* and *meningeal-stromal* TMs. Four TMs were injury-specific and localised to the lesion: *acute epicentre*, *adjacent to epicentre*, *fibroblast core* and *myeloid*. Thus, our data-driven approach resolved the injured spinal cord into anatomically and pathologically distinct TMs.

The injury-associated TMs showed distinct cellular compositions and their presence changed across time (**Figure 4A,B**). The *fibroblast core* was detected within the lesion epicentre specifically at 7 dpi, where it was enriched not only for fibroblasts but also for a distinct lipid-processing macrophage population described above (Macro_lipid_pro_3; *Hmox1, Nme1*) and endothelial tip cells. The *myeloid* TM was enriched for lipid processing macrophages, particularly the *Apoe/Trem2* expressing Macro_lipid_pro_1 and *Fabp5/Gpmnb*-high Macro_lipid_pro_2 populations, along with a minority fibroblast population (**Figure 4A,B**). Two meninges-associated TMs shared enrichment for classical endothelial cells and Mg_DAM_2, but the *meningeal-stromal* TM was additionally characterised by fibroblasts and calcium-binding macrophages (Macro_Ca2+_1). The TM *adjacent to the epicentre* was distinguished by abundant Mg_DAM_3, reactive astrocytes, and the oligodendrocyte population that preferentially localised to white matter in sham tissue, representing the glial scar (**Figure 4A**).

Beyond their cellular composition and anatomical organisation, the SCI TMs were also distinguished by spatial gene programs (GPs) identified by NicheCompass. These GPs broadly segregated normal versus injured spinal cord TMs, recapitulating expected signalling programs within these tissue compartments (**Figure 4C**). *GM laminae* TMs showed enriched activity of GPs related to neuronal function, including programs driven Nrxn1 and Nlgn signalling^50,51^, whereas injury TMs were enriched for GPs associated with injury response (Anxa2^52^ ^53^), ECM remodelling (Adam12, Thbs2^54^) and lipid processing (Abca1^55^) (**Figure 4C**). Individual TMs also showed distinct GP activities, such as dorsal GM laminae marked by regional neuronal signalling programs (Cck, Sst, Npy, Tac2^56^), whilst white matter showed enriched activity of a C4b-associated GP, concordant with the WM localisation of the C4b-high oligodendrocyte state identified in our atlas (**Figure S9**). The acute epicentre instead showed enriched activity of the Mmp9 signalling programs associated with blood-brain barrier breakdown in acute injury^57^ (**Figure 4D**).

Together, these findings provide an unbiased set of principles that refine the definition of scar tissue after SCI. This reveals a structured and evolving tissue architecture composed of distinct cellular environments and signalling representing critical determinants of repair.

### Temporal remodelling of the SCI epicentre coordinates inflammatory and basement membrane-associated stromal microenvironments

Fibrotic scarring is a central component of the SCI tissue response^58–60^. Recruitment of stromal fibroblasts and ECM deposition supports wound closure and restores tissue integrity. However persistent fibrotic scar tissue is also associated with limited axon regeneration^61,62^. Consistent with this dual role, partial attenuation of scarring can promote axonal growth whereas excessive suppression can compromise wound repair ^63,64^.

Recent lineage-tracing and single-cell studies have refined the cellular origins and heterogeneity of the fibrotic scar. These studies show that scar-forming stromal cells can arise from anatomically distinct perivascular and meningeal-associated populations^62,64^. However, scar formation is unlikely to be determined by stromal lineage identity alone. At the lesion epicentre, fibroblasts are embedded within inflammatory, vascular and matrix-rich environments that change rapidly after injury. We therefore investigated our Xenium data to ask whether stromal heterogeneity reflects the gradual accumulation of scar tissue, or instead the emergence of distinct multicellular tissue niches over time.

We identified two dominant stromal TMs at the lesion epicentre, the *fibroblast core* and *meningeal–stromal*, that showed distinct spatiotemporal organisation (**Figure 5A**). The *fibroblast core* TM mainly existed at 7 dpi and dominated the lesion epicentre. In contrast, the *meningeal-stromal* TM was restricted to the meningeal compartment in the sham spinal cord and up to 14 dpi, and subsequently occupied the lesion epicentre at 14 and 28 dpi. Thus, rather than undergoing progressive scar accumulation, the lesion epicentre transitions in a temporally ordered manner between distinct stromal TMs (**Figure 5A**).

**Figure 5.**
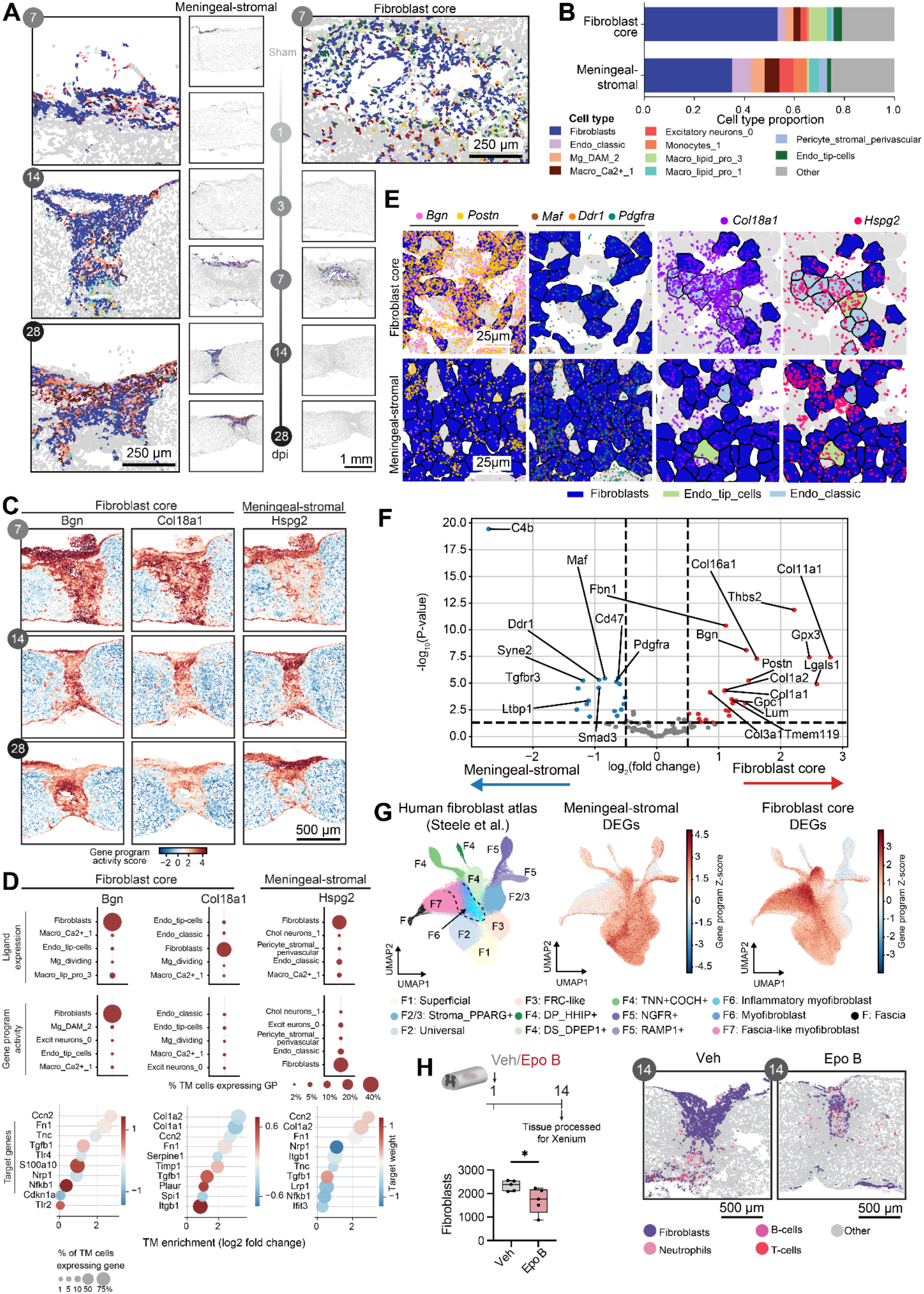
Temporal remodelling of the spinal cord injury epicentre from a biglycan rich fibrotic core to a meningeal-stromal matrix. A. Single cell spatial maps of ten most abundant cell types within meningeal-stromal (left) and fibroblast core (right) TMs in Xenium sections spanning sham to 28 dpi. B. Relative proportion of top 10 most abundant cell types in fibroblast core and meningeal-stromal TMs. C. Single cell spatial maps of NicheCompass gene program (GP) activity score for top significant gene programs within the fibroblast core (Bgn, Col18a1) and meningeal-stromal (Hspg2) at 7, 14, 28 dpi. D. Ligand gene expression, GP activity and downstream target genes for Bgn, Col18a1 and Hspg2 programs in the corresponding fibroblast TMs. (Top, middle) Dot plots show the ligand gene expression and GP activity (colour) across top expressing cell types within the respective TMs (size indicates cell type proportion per TM). (Bottom) ordered by log2 fold-change enrichment within selected TMs relative to all other cells, and colours indicate predicted direction and magnitude of up- or downregulation downstream of ligand genes. Cell types with >2% abundance within the TM were plotted. E. Single cell spatial gene expression maps of Bgn, Postn, Col18a1 (enriched in fibroblast core) and Maf, Ddr1, Pdgfra and Hspg2 (enriched in meningeal stromal). Spots represent individual RNA transcripts and segmentation masks highlight relevant cell types (colours). F. Volcano plot depicting -log10 P-values and log2 fold-change from pseudobulk DEG analysis results between fibroblast cells in meningeal-stromal and fibroblast core TMs (significant at Benjamini-Hochberg adjusted P-value < 0.05 and |log2(fold-change)| ≥ 1). G. Enrichment of fibroblast DEG signatures specific to meningeal-stromal and fibroblast core TMs from (F) mapped to a human skin fibroblast atlas ^75^. Z-scores represent enrichment of DEGs as a combined gene program, scored per cell, relative to baseline expression across the fibroblast atlas. H. Timeline of spinal contusion injury and Veh/Epo B injection (1 dpi). (Bottom left) Absolute abundance of fibroblasts at 14 dpi following Veh/Epo B injection (t-test, p=0.043). (Right) Single cell spatial maps of neutrophils, B-cells and T-cells identified as co-occurring with fibroblasts in neighbourhood enrichment analysis in 14 dpi Veh/Epo B sections (n=5 respectively).

Although broadly similar in their cellular composition, the two stromal TMs housed distinct myeloid and vascular states (**Figure 5B**). The *fibroblast core* was distinguished by enrichment of stress-adapted myeloid cells (Macro_lipid_pro_3), marked by *Hmox1*, *Pde4d*, *Nme1*, *Spp1*, and *Lgals3* (**Figure 3B**), whereas the *meningeal-stromal* TM showed greater representation of calcium-binding myeloid cells (Macro_Ca+_1, Monocytes_1) together with vascular-associated populations, including Endo_classic and pericyte_stromal-perivascular cells, consistent with a more cellularly diverse stromal-remodelling compartment (**Figure 5B)**. We then examined whether these two stromal TMs showed distinct cellular signalling.

Both compartments showed enriched activity of cellular interaction programs associated with the ECM, including GPs driven by Adam12, Thbs2, Tgfb1 and Col1a1 signalling^54^ with the *fibroblast core* showing higher overall activity (**Figure 4C**). As ECM composition influences both axon regeneration and tissue remodelling, we examined these programs in closer detail. To interpret their putative biological functions, we prioritised GPs that are differentially enriched in TMs and that show consistent spatial co-expression and high gene-importance scores of their constituent ligands, receptors and downstream target genes (**Methods**). This revealed a broad set of interaction programs enriched in the *fibroblast core*, including GPs driven by Bgn, Col18a1, Anxa2, Thbs2, Fn1, Postn, Lgals1 and Igf signalling, whereas Hspg2- and Nid1-associated programs showed enriched activity in the *meningeal–stromal* TM (**Figure 5C, S11D**).

In the *fibroblast core,* biglycan (*Bgn*) expression was strongly enriched in fibroblasts, and the activity of the corresponding interaction program was likewise concentrated in fibroblasts, with some minor activity in Mg_DAM_2 and Endo_tip cells (**Fig. 5D-F**). Biglycan can act as an endogenous danger signal through TLR2 and TLR4 receptors, activating NF-κB-dependent innate immune responses^65–67^. Consistently, the positively weighted target genes in the Bgn GP (i.e. predicted receptors and upregulated downstream genes ^49^) included the *Tlr2*, *Nfkb1*, and *S100a10,* suggesting *Bgn* induces innate inflammatory signalling and matrix remodelling. Conversely, negatively weighted target genes (i.e. inversely correlated with or downregulated by Bgn signalling) included *Tlr4*. Hence, the *fibroblast core* is marked by a fibroblast-centred inflammatory matrix program predicted to be driven by Bgn and a TLR2-skewed NFκB response.

Several other *fibroblast core* enriched interaction programs reinforced a fibroblast-dominated wound-matrix state. Fn1, Postn and Thbs2 GPs showed enriched activity predominantly in fibroblasts and implicated complementary aspects of provisional matrix deposition, adhesion and matrix organisation. The *Fn1* program showed upregulated expression of *Col1a2*, *Ccn2*, *Fn1* and *Timp1*, alongside the integrin subunits *Itgb1* and *Itgav* and injury-associated regulators *Jun* and *Hif1a* (**Figure S11D**), suggesting coordinated matrix deposition, integrin-mediated adhesion and tissue remodelling^68^. The *Postn* GP showed upregulation of *Itgb3*, *Ccl7* and *Tie1*, but predicted downregulation of *Itgav* (**Figure S11D**), suggesting links to cell–matrix adhesion, chemotactic signalling and vascular remodelling^69^. The *Thbs2* ligand–receptor GP was similarly enriched in fibroblasts, although its only annotated target, *Ltbp1*, showed a weak negative association (**Figure S11D**). Together, these programmes highlighted the fibroblast-associated matrix response within the *fibroblast core*.

The *fibroblast core* contained a distinct programme centred on collagen XVIII (*Col18a1*). *Col18a1* expression peaked in Endo_tip and Endo_classic cells and was also detected in fibroblasts (**Figure 5D,E**). The corresponding GP activity was highly enriched in endothelial cells and extended to dividing microglia (**Figure 5D**). Upregulated targets included *Itgb1* and *Plaur*, implicating integrin-associated adhesion and the uPA–uPAR system involved in pericellular proteolysis, focal-adhesion turnover and cell migration^70^ (**Figure 5D**). Additional positive associations with *Timp1* and *Tgfb1*, alongside downregulation of *Col1a1*, *Col1a2*, *Ccn2* and *Serpine1*, suggested a matrix-remodelling programme distinct from the collagen-deposition signature associated with *Fn1*. These findings were consistent with previous reports localising collagen XVIII/endostatin to vessel walls and activated microglia/macrophages in regions of vascular remodelling and pruning after SCI^71^.

Other core-enriched GPs further distinguished the cellular responses within this microenvironment. In addition to fibroblasts, *Anxa2* activity was enriched in Endo_tip cells, with positive associations with *S100a10*, *Nrp1*, *Fabp4* and *Tgfb1*, but negative associations with *Col1a2*, *Ccn2*, *Fn1* and *Serpine1* (**Figure S11D**). As ANXA2 forms a cell-surface complex with S100A10 that facilitates plasmin generation^72^, this profile was consistent with endothelial pericellular proteolysis and vascular remodelling within the core. In contrast, *Lgals1* GP activity was shared between fibroblasts and Macro_lipid_pro_3, with strong positive associations with *Rhoa* and *Hif1a*, and downregulation of *Col1a2*, *Ccn2*, *Tgfb1* and *Plaur* (**Figure S11D**). This profile suggested a galectin-associated response involving cytoskeletal regulation and cellular adaptation across stromal and myeloid populations. An additional Igf1 GP showed enriched activity predominantly in fibroblasts, although *Igf1* expression also extended to Macro_lipid_pro_3 and Mg_dividing cells. Upregulated targets included the matrix-associated genes *Lum* and *Acan*, alongside *Fabp5*, *Coro1a* and *Srm* (**Figure S11D**), suggesting a growth-factor-associated programme linking matrix organisation with metabolic and cytoskeletal responses. Together with the *Bgn*, *Fn1* and *Col18a1* programmes, these findings indicate that the *fibroblast core* comprised distinct but spatially associated fibroblast, endothelial and myeloid responses, extending beyond a purely fibroblast-autonomous scar response.

The *meningeal–stromal* TM instead showed greater enrichment of Hspg2- and Nid1-associated programmes, consistent with a basement-membrane-rich environment (**Figure 5C, S11C**). *Hspg2* was expressed by fibroblasts, pericyte_stromal_perivascular cells and Endo_classic cells. However, *Hspg2* expression within fibroblasts was comparable between the *fibroblast core* and *meningeal–stromal* TMs, indicating that the stronger enrichment of the GP in the latter was not explained by fibroblast ligand abundance alone. Instead, *Hspg2* GP activity was elevated in additional vascular (pericyte_stromal_perivascular, Endo_classic) and myeloid (Macro_Ca2+_1) populations in the *meningeal-stromal* TM (**Figure 5D**).

As a basement-membrane proteoglycan, HSPG2 (perlecan) can organise extracellular matrix components and regulate local growth-factor availability. Consistent with these functions, the *Hspg2* GP showed predicted upregulation of *Col1a2*, *Ccn2* and *Tgfb1*, suggesting links between matrix organisation and growth-factor-associated stromal remodelling. Conversely, predicted downregulation of *Nrp1*, *Lrp1*, *Itgb1*, *Tnc*, *Nfkb1* and *Ifit3* (**Figure 5D**) distinguished this programme from the provisional-matrix, inflammatory and vascular-remodelling features of the *fibroblast core*. The concurrent enrichment of the *Nid1* GP was notable given the established interaction between nidogen-1 and perlecan in basement-membrane assembly^73^. The Nid1 GP showed upregulation of *Ccn2* and *Fn1*, alongside *Jun*, *Itgb3* and *Smad3*, suggesting links to cell–matrix adhesion and stromal remodelling. Negative associations with *Egfr*, *Klf4*, *Abca1* and *Cdkn1a* further distinguished this programme (**Figure S11C)**. Together, these findings suggest that Hspg2 and Nid1 capture complementary aspects of basement-membrane organisation and matrix-associated signalling within the multicellular *meningeal–stromal* TM.

Together, these analyses showed that the two injury-epicentre stromal microenvironments differed in both the relative strength and cellular deployment of ECM-associated programmes. The *fibroblast core* showed stronger fibroblast-centred Bgn and Fn1 activity alongside endothelial–myeloid Col18a1-associated remodelling, whereas the *meningeal–stromal* TM showed greater multicellular engagement of Hspg2- and Nid1-associated basement-membrane programmes.

### Early fibroblast response to SCI recapitulates pan-myofibroblast programs

The cellular interaction programs described above indicated divergent fibroblast states across the injury-associated stromal TMs. To further investigate these states and define their molecular signatures, we performed differential gene expression (DEG) analysis of fibroblasts across the two stromal TMs in Xenium data (**Figure 5F**). Fibroblasts in the *fibroblast core* were enriched for genes associated with fibrillar scar matrix production and organisation, including *Col1a1*, *Col1a2*, *Col3a1*, *Thbs2*, *Col16a1*, *Bgn*, *Fbn1* and *Lum* (Wald test, FDR-adjusted P-value < 0.05 and |log_2_(fold-change)| ≥ 0.5, **Methods**), consistent with a matrix-producing scar fibroblast state previously described in lineage-traced perivascular- and meningeal-derived fibroblasts^61,64^.

By contrast, fibroblasts in the *meningeal–stromal* TM upregulated *Ddr1*, *Tgfbr3*, *Smad3*, *Ltbp1*, *Pdgfra*, *Maf*, *Syne2*, *C4b*, and *Cd47* (**Figures 5E,F, S12A,B**), consistent with a matrix-sensing and TGF-β-responsive stromal phenotype. Notably, *Ddr1* encodes a collagen-activated receptor involved in cellular sensing of the ECM^74^, whereas *Maf* has been implicated in maintaining fibroblast state and restraining fibroblast-to-myofibroblast differentiation, further distinguishing these cells from the strongly matrix-producing fibroblasts of the *fibroblast core*. The minority fibroblast population in the *myeloid* TM showed a similar gene expression signature to *meningeal–stromal* fibroblasts (**Figure S12D)**, consistent with the temporal co-occurrence of these two TMs (**Figure 4A**). Prior lineage-tracing and scRNA-seq studies resolved scar-forming fibroblast heterogeneity principally according to gross anatomical origin^62,64^. In contrast, our analysis places fibroblast states within data-driven multicellular TMs, and shows that their deployment is coupled to a temporally ordered reorganisation of the lesion epicentre (**Figure 5E**).

We then compared these states to human fibroblasts across health and disease by examining the differential gene expression signatures identified above in a recent integrated human fibroblast atlas^75^. The *fibroblast core* signature showed its greatest enrichment in inflammatory myofibroblasts (the F6 cluster) in the Steele atlas (**Figure 5G & S12C, Table S7).** In contrast, the *meningeal-stromal* signature did not show distinct enrichment amongst fibroblast states represented in this atlas, suggesting this state is poorly captured by peripheral tissue fibroblast classifications and may instead reflect adaptation to the specialised CNS environment (**Figure 5G & S12C**). Thus, distinct fibroblast states are associated with different stages of the lesion spatiotemporal trajectory, transitioning from a conserved myofibroblast-like matrix producing scar phenotype to a matrix responsive meningeal-stromal state as the injury TMs reorganise.

We next asked whether our single cell spatially resolved atlas allows assessment of perturbations on the injured spinal cord. We therefore tested the effect of the microtubule stabilising drug epothilone B (Epo B), an established preclinical regenerative treatment^59,76^. Consistent with previous findings^59^ Epo B treatment reduced the overall number of fibroblasts within the injured tissue. Intriguingly, we found that the remaining fibroblasts showed increased spatial association with adaptive immune cells and neutrophils (**Figure 5H & S12E**). Thus, pharmacological attenuation of the fibrotic response not only reduced fibroblast accumulation but also altered the cellular context of the residual stromal compartment, indicating that lesion-associated fibroblast TMs can be experimentally remodelled.

Together, these data extend lineage- and cell-state models of fibrotic scar formation by showing that stromal repair after SCI is organised into temporally ordered multicellular TMs. The early *fibroblast core* TM is characterised by fibrillar scar ECM and Bgn-linked inflammatory matrix signalling, whereas the later *meningeal-stromal* TM is enriched for basement membrane-associated Hspg2 and Nid1 programs together with distinct vascular and immunoregulatory features. Pharmacological treatment with Epo B reduced fibroblast accumulation and altered the spatial context of the remaining fibroblasts, demonstrating that lesion-associated stromal organisation can be experimentally remodelled. Thus, ECM heterogeneity is not merely a marker of fibroblast identity but a defining and potentially tractable feature of niche-level transitions at the lesion epicentre.

### Single cell spatial atlas of human SCI

Having generated a comprehensive single-cell spatial atlas of mouse SCI, we next asked to what extent its cellular and tissue-level features were conserved in human post mortem tissue and where they differ. We profiled transverse spinal cord sections from five donors with SCI using the Xenium Prime 5,001-plex probe panel, sampling both the lesion epicentres and the more rostral or caudal regions (**Figure 6A)**. In total, we analysed 12 sections spanning acute (6.1 dpi as the earliest time point) to 5.6 months post injury (mpi). Single cells were segmented using Proseg^77^ to correct contaminating gene expression across neighbouring cells, with subsequent quality control and filtering yielding 854,165 cells for downstream analysis (**Methods, Figures 6A, S13A, Table S8, Table S9**). To further account for spatial gene expression contamination and batch effects across donors, we obtained a corrected low-dimensional representation of Xenium gene expression with ResolVI^78^.

**Figure 6.**
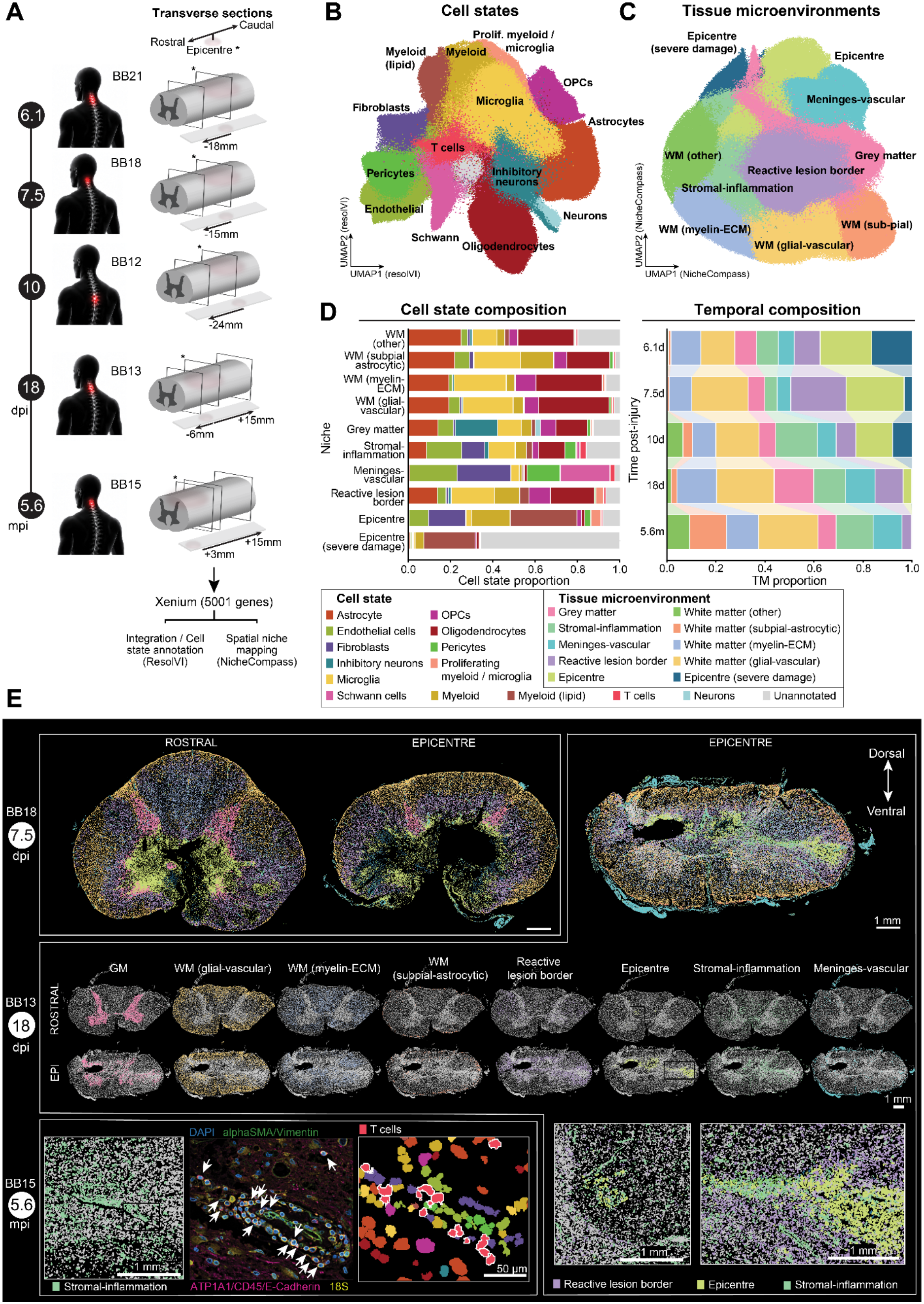
Single cell spatial mapping of recurring TMs across human SCI. A. Schematic depicting human SCI donor characteristics, tissue sampling and computational mapping of cell states and spatial TMs in Xenium Prime data. The schematic specifies: (left) timepoints; (centre) injury site in red; (right) transverse sectioning plan of epicentre with rostral and/or caudal section distances. BB: biobank donor identifier, dpi: days post-injury, mpi: months post-injury. B. ResolVI batch-corrected UMAP embedding with broad cell state annotation. C. NicheCompass integrated UMAP embedding with identified TMs. D. Bar plots depicting cell state proportion in each TM (left) and relative proportion of TMs across timepoints. E. Single cell spatial maps of TMs identified in human SCI across multiple donors. (Top left) Rostral and epicentre transversal sections depicting complete TM composition at 7.5 dpi. (Top right) Combined injury TMs (meninges-vascular, stromal-inflammation, epicentre, reactive lesion border) in 18 dpi epicentre section. (Bottom right) Single cell spatial plots of injury TMs in 18 dpi epicentre boxed area. (Bottom) Segmented vasculature within Stromal inflammation TM highlights extravasation of T-cells at 5.6 mpi.

In the absence of a matching sc/snRNA-seq reference, we directly annotated cell states in our human SCI Xenium data. Canonical marker genes resolved neuronal, glial, endothelial, pericyte, Schwann cell, lymphoid, and myeloid populations (**Figure 6B, S13B**). To characterise the spatial organisation of these cell states, we used NicheCompass. This analysis resolved ten recurring TMs across donors with distinct cellular compositions (**Figures 6B,C, and D, S13C**), comprising GM, four WM microenvironments, two injury-epicentre microenvironments, a reactive lesion border, and two stromal microenvironments. These compartments were recovered across both rostral and epicentre sections and could be visualized as discrete spatial domains within individual donors (**Fig. 6E, S13C**).

Amongst the human SCI TMs, spared *GM* was distinguished by its neuronal composition. In contrast we resolved 4 TMs in the WM. The most abundant WM one, *WM_glial_vascular*, contained oligodendrocytes (33%), microglia (24%), OPCs (7%), endothelial cells (5%), and myeloid cells (5%). It expressed myelin-associated genes, including *MOG*, *CNP*, and *CNTN2*, together with astrocytic and barrier-associated genes such as *AQP4*, *FAM107A*, *APLNR*, and *TJP2*. A related *WM_myelin_ECM* TM had a similar cellular composition but was distinguished by ECM associated genes, including *BCAN*, *TNR*, and *PTPRZ1*, alongside *MOG* and *OLIG1* .

A third TM, *WM_subpial_astrocytic*, contained microglia (22%), oligodendrocytes (20%), and astrocytes (22%) and localised to the meningeal surface. Its expression of *AQP4*, *SLC1A3*, *SOX9*, *DTNA*, and *TJP2* was consistent with a glia limitans-associated compartment enriched for astrocytic endfoot and tissue-interface programs^79^. A minor fourth TM lacked a clear spatial preference or distinguishing molecular signature.

Two TMs occupied the injury epicentre. The major *epicentre* TM was almost entirely depleted of astrocytes and contained lipid-processing myeloid cells (31%), other myeloid cells (18%), fibroblasts (18%), endothelial cells (9%), and proliferating myeloid cells (5%). A smaller *epicentre_lipid_severe_damage* TM contained predominantly lipid-processing myeloid cells together with cells that passed quality control but could not be confidently annotated, consistent with extensive tissue damage. Epicentre-associated TM were detected in donors BB12, BB13, BB18, and BB21, but not BB15 (the more “chronic” donor). Instead, in BB15 Schwann cells could be seen in parenchyma, providing single-cell spatial resolution of the Schwannosis previously described histologically in human SCI^80^.

Adjacent to the injury core, the r*eactive_lesion_border* TM was enriched for oligodendrocytes (21%), microglia (20%), and OPCs (10%). This TM combined markers of axonal injury and structural plasticity, including *GAP43*, *MAP1B*, and *TUBB2B*; matrix remodelling and glial border formation, including *TNC*, *PDPN*, *ANXA2*, and *SERPINA3*; and phagolysosomal lipid processing, including *CTSL*, *CD68*, *MSR1*, and *LIPA*. These features defined a damaged lesion-border compartment in which injured white-matter elements, reactive glia, and myeloid cells were spatially organised around the injury core^33,81^ (**Figures 6 D, E**).

We also identified two stromal TMs. *Meninges_vasculature* mapped predominantly to the meningeal surface and was enriched for fibroblasts (25%), endothelial cells (22%), pericytes (16%), and peripheral Schwann cells (23%). *Stromal_inflammation* also mapped to the meninges but extended into damaged parenchyma and contained endothelial cells (17%), microglia (13%), and fibroblasts (11%). At 5.6 months post-injury, T-cells were observed in close association with vessels within this TM, including cells positioned across the vascular boundary, consistent with T-cell extravasation **(Figure 6E**, bottom left). Pathology-associated microenvironments were also detected in relatively preserved rostral tissue, demonstrating that spatially organised injury responses extended along the spinal cord beyond the lesion epicentre (**Figure 6E**, bottom right).

### Spatial heterogeneity of cellular responses in human SCI

Next, we examined the regional heterogeneity of cellular populations in human SCI, focussing on whether the myeloid, astrocyte and fibroblast transcriptional states diversified across spatial TMs alike mouse SCI. Myeloid states showed the most distinct regional patterns, where the lipid-processing myeloid cells occupied the most severely damaged tissue and partially overlapped proliferating myeloid and microglial populations at 7.5 dpi, resembling the pattern observed in mice (**Figure 7A**). These cells were spatially separated from most astrocytes and other microglial populations. Nevertheless, an isolated astrocyte-rich region persisted within damaged tissue and may represent spared astrocytic tissue bridges^82^ (**Figure 7A, bottom left inset**).

**Figure 7.**
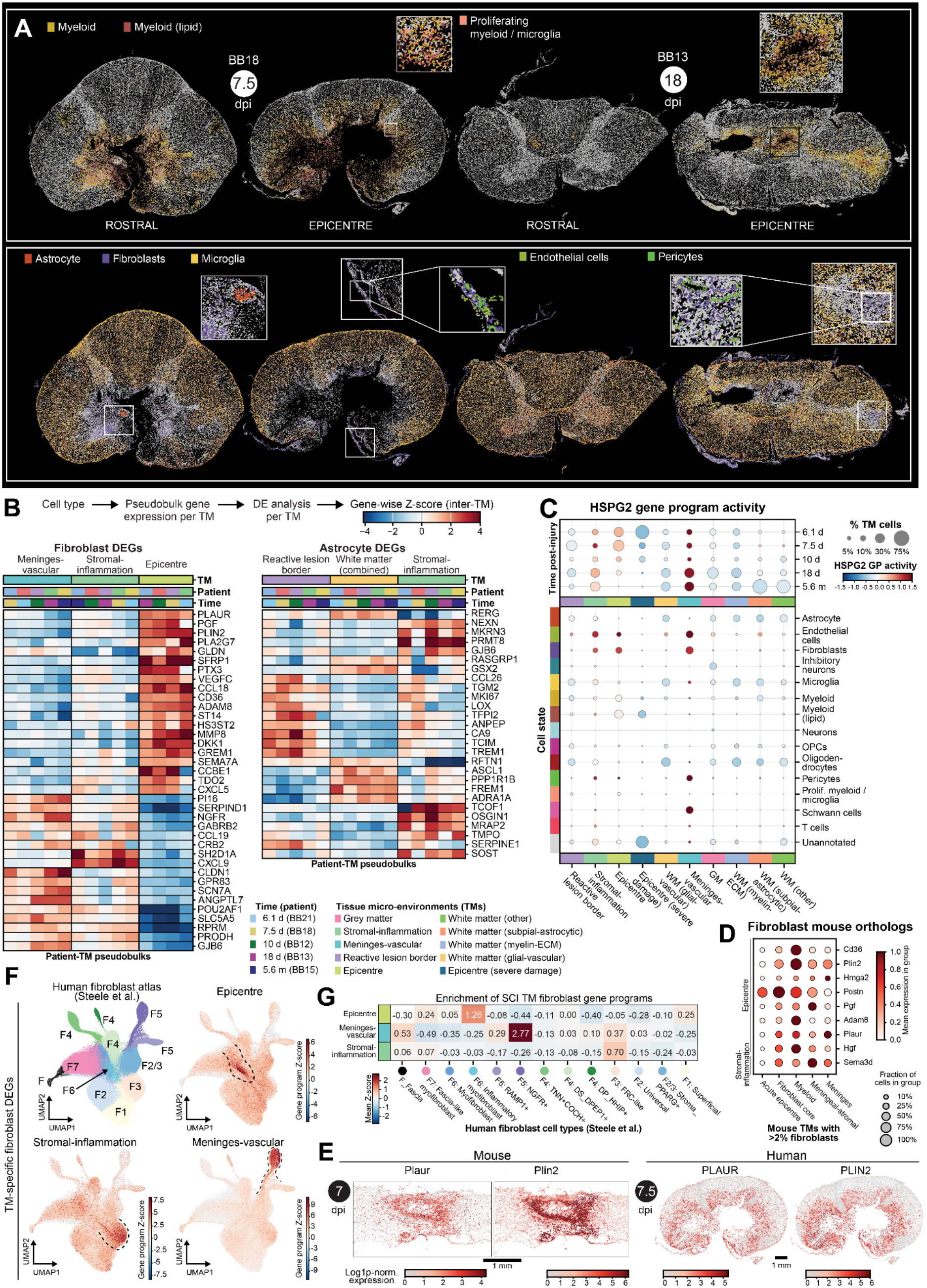
Spatial heterogeneity of human spinal cord injury cell states reveals conserved fibroblast responses with mice. A. Single cell spatial plots of myeloid (top) and glial (bottom) cell states in 7 days post-injury (dpi) (left-most) and 18 dpi (right-most) rostral and epicentre sections. (Bottom) Astrocyte clusters and fibroblast co-localisation with endothelial cells and pericytes at single-cell resolution (inset). B. Fibroblast and astrocyte differential gene expression (DGE) analysis between tissue microenvironments (TMs). (Top) Workflow: TM transcriptome pseudobulks are constructed per patient, then DGE analysis between TMs is run, and next gene-wise Z-scores are calculated with respect to other TMs. (Bottom) Heatmaps with fibroblast and astrocyte gene Z-scores for differentially expressed genes (DEGs) per TM. C. NicheCompass gene program (GP) activity of HSPG2 (perlecan). (Top) Dot plot of GP activity per TM across timepoints post-injury (d: day, m: month). (Bottom) Dot plot of cell state-specific GP activity per TM. D. Dot plot showing variance-scaled and log-transformed mouse ortholog gene expression (x-axis) of human fibroblast DEGs from stromal-inflammation and epicentre TMs (x-axis). Only mouse TMs consisting of >2% fibroblasts are displayed. E. Single cell spatial plots illustrate two key human epicentre TM fibroblast DEGs PLAUR and PLIN2 in human 7.5 dpi and mouse 7 dpi tissue section. Log-transformed gene expression is shown in section-specific scares, distance scales are shared. F. Enrichment of fibroblast DEGs specific to epicentre, stromal-inflammation and meninges-vascular TMs from (panel B) mapped to reference human fibroblast types ^75^. Z-scores represent enrichment of TM-specific DEGs as a combined gene program, scored per cell, relative to baseline expression across the reference atlas. Cell types with highest enrichment per TM (panel E) are highlighted. G. Mean Z-scores of TM fibroblast gene programs enrichment in reference atlas highlight myofibroblasts (F6), NGFR+ (F5), and FRC-like (F3) fibroblasts.

As astrocytes and fibroblasts were distributed across multiple TMs, we next asked whether their transcriptional states varied according to their spatial context. We performed DEG analysis using patient-level pseudobulk transcriptomes for each TM and visualised TM-associated DEGs using gene-wise z-scores (**Figure 7B).**

Astrocytes at the *Reactive_lesion_border* displayed the strongest injury-associated program. They expressed inflammatory and immune-interacting genes, including CCL26, TREM1, and ANPEP; matrix-remodelling genes, including TGM2, LOX, and TFPI2; the proliferation marker MKI67; and the hypoxia-associated gene CA9. Expression of TCIM further indicated altered transcriptional and tissue-remodelling activity (**Figure 7B)**. Together, these features defined a proliferative, hypoxia-associated, and matrix-remodelling astrocyte state positioned between severely damaged and relatively preserved tissue (**Table S10**).

Astrocytes within *Stromal_inflammation* instead expressed PRMT8, TCOF1, OSGIN1, MRAP2, and TMPO, consistent with a distinct stress-associated state involving oxidative-stress responses and transcriptional and nuclear remodelling. By contrast, WM astrocytes were enriched for RERG, RFTN1, and ADRA1A, defining a comparatively preserved state with distinct membrane-signalling and adrenergic-response features (**Figure 7B, Table S11, Table S12**). Thus, human astrocytes adopted distinct transcriptional responses according to their surrounding microenvironment.

Fibroblasts were enriched in three stromal TMs across the injured parenchyma and the vascular-associated meningeal regions, similar to their organisation in mouse SCI. In the *epicentre* TM, fibroblasts expressed a coordinated injury-associated programme encompassing ECM degradation and remodelling, including *PLAUR*, *ST14*, *MMP8, PTX3* and ADAM-family genes^83^, vascular-associated signalling, including *PGF* and *VEGFC*^84^, and regulators of stromal activation and tissue patterning, including *DKK1*, *GREM1*, *SFRP1* and *SEMA7A*^85,86^. They also upregulated the lipid-handling genes *PLIN2*, *PLA2G7* and *CD36*.

Together with *CCL18* and *TDO2*, these features defined an injury-adapted epicentre fibroblast state integrating lipid metabolism, inflammatory signalling, angiogenesis and active matrix remodelling^87,88^ (**Figure 7B, Table S13, Table S14**).

### Conserved and divergent stromal organisation between mouse and human SCI

Given their broadly similar regional diversification across species, we next examined whether fibroblast responses are molecularly conserved across mouse and human SCI. NicheCompass resolved limited GPs in the human samples, most likely due to lower sensitivity of gene expression detection with Xenium Prime (**Figure S13D)**. Importantly however, we identified HSPG2 as a significant stromal programme in both species. In human tissue, *HSPG2* activity was concentrated in the *Meninges_vasculature* and *Stromal_inflammation* across the sampled injury stages (**Figure 7C**). Within these environments, activity was detected in fibroblasts, endothelial cells and pericytes, as well as in Schwann cells within *Meninges_vasculature*. The human *HSPG2* programme showed upregulation of genes involved in cell adhesion, ECM organisation and tissue-interface remodelling, including *CDH2*, *TNC*, *DAG1*, *CCN2*, *VCAM1* and *ITGA2*^89–91^. Conversely, inflammatory and hypoxia-associated genes including *TNF*, *NOS2*, *IFNG*, *CA9* and *ANGPTL4* were downregulated^92^. Thus, although the precise downstream program differed from mouse, HSPG2 similarly marked a comparatively organised stromal environment distinct from the highly inflammatory and metabolically stressed injury core.

Next, we asked whether the regional human SCI fibroblast signatures were reproduced in mice. The human TM-specific fibroblast DEGs derived from the standard Xenium prime panel (**Figures 7D, S13D**) showed limited overlap with our bespoke Xenium probe panel for mouse SCI (n=9 genes) (**Figure 7D, Table S15**). Despite this limitation, we observed that the human *epicentre* fibroblast DEGs showed elevated expression in analogous mouse TMs, *myeloid* and *fibroblast core*. These included mouse ortholog genes associated with lipid handling (*Cd36*, *Plin2*) and matrix remodelling (*Adam8, Plaur, Postn*) (**Figure 7D**). This suggested partial conservation of injury-associated fibroblast transcriptional responses across species, extending beyond the spatially defined fibroblast core to fibroblasts embedded within myeloid-rich microenvironments. In particular, we noted spatially conserved expression of *PLAUR* and *PLIN2*, which respectively encode components associated with pericellular proteolysis and intracellular lipid storage ^83,93^, in damaged tissue regions between human 7.5 dpi and mouse 7 dpi sections (**Figure 7E**). Alongside the inclusion of Plaur in the mouse *fibroblast core* Col18a1 gene program (**Figure 5C,D**), these observations provided further evidence of shared proteolytic and lipid processing features of the human and mouse injury-associated fibroblast responses. Two human *stromal-inflammation* fibroblast genes also expressed across mouse injury-associated fibroblasts, yet their profiles differed: *Hgf* was most prominent in the *Myeloid* TM, whereas Sema3d showed its greatest expression in Meningeal-stromal fibroblasts (**Figure 7D**).

Given the limited overlap of fibroblast genes between the mouse and human Xenium probe panels, we examined whether the regional fibroblast signatures across species correspond to similar cell states in the *Steele et al.* human fibroblast scRNA-seq atlas^75^. The human *epicentre* fibroblast signature showed its greatest enrichment in inflammatory myofibroblasts (the F6 cluster) in the Steele atlas^75^ (**Figure 7F,G**), akin to our observations on the early mouse epicentre fibroblasts from the *fibroblast core* (**Figure 5G**). These results indicated shared inflammatory and matrix-remodelling features of fibroblasts within the injury core across both species.

In contrast, the human *stromal-inflammation* fibroblast signature showed its greatest enrichment in fibroblastic reticular cell (FRC)-like fibroblasts (the F3 cluster) (**Figure 7F,G**). Steele et al. characterised these fibroblasts as immune-interacting stromal populations and identified a disease adapted F3 state associated with CXCL9 expression, which was also enriched in our *stromal-inflammation* fibroblasts. Similar immune-interacting fibroblast responses have recently been identified following experimental brain injury, where specialised fibroblast populations contribute to the organisation and maintenance of lymphocyte-associated niches^94^. Given that *stromal-inflammation* extended from meningeal associated regions into damaged parenchyma, its transcriptional similarity to FRC-like fibroblasts suggests a potentially specialised stromal response associated with immune organisation at the injured tissue interface.

Finally, the human *meninges-vasculature* fibroblast signature was most enriched in NGFR+ fibroblasts (the F5 cluster) (**Figure 7F,G**), a Schwann-associated stromal population^75^, consistent with the nerve and tissue interface features of this TM. Hence, despite their shared meningeal association and HSPG2 programme enrichment, *meninges-vasculature* and *stromal-inflammation* TMs showed distinct fibroblast transcriptional identities, corresponding to nerve-associated and immune-interacting stromal states, respectively. These human meningeal-associated signatures differed from the mouse *meningeal-stromal* signature in their correspondence with the reference atlas. Whereas the human signatures preferentially associated with the F5 and F3 clusters, the mouse meningeal-stromal fibroblast signature showed limited correspondence with the reference fibroblast states (**Figure 5G**). Unlike the shared myofibroblast-associated features of the injury core, these comparisons therefore did not establish a direct equivalent of either human meningeal-associated fibroblast signature within the mouse *meningeal-stromal* TM.

Taken together, while our human samples did not capture the temporal stromal transition resolved in mouse, our observations reveal both shared and distinct features of fibroblast regional diversification across species. Human fibroblasts within the injury epicentre adopted an inflammatory, lipid-processing and matrix-remodelling programme resembling inflammatory myofibroblasts and share molecular features with fibroblasts in mouse injury-associated microenvironments. The enrichment of *HSPG2*-associated programmes in meningeal–stromal environments further supported shared features of stromal organisation. However, the human meningeal-associated fibroblast signatures were not directly recapitulated in mouse SCI. These findings support partial conservation of injury-associated fibroblast responses and stromal programmes, while resolving specialised human fibroblast signatures potentially associated with tissue-interface organisation and immune interactions. Thus our resource was able to identify conserved and specialised cellular and gene programs across species.

## Discussion

This study establishes SCI as a dynamic sequence of spatially organised multicellular tissue microenvironments. By connecting cell states to their tissue context across injury progression and extending this framework to human pathology, the atlas identifies when and where potentially tractable processes emerge. The data and interactive portal provide a resource for testing how glial borders, immune domains and stromal transitions constrain or support repair. More broadly, the findings suggest that effective intervention may require not only targeting particular cell states or pathways, but also selecting the appropriate spatial compartment and stage of lesion evolution.

Single-cell studies have established the diversity of cellular responses to SCI, but how these states are organised within the evolving lesion remains incompletely understood. By integrating single-cell references with spatial profiling, we resolved three linked features of injury progression: temporally distinct astrocyte responses at the lesion border, spatially graded myeloid populations with different metabolically-associated transcriptional signatures, and a shift between stromal environments with distinct immune, vascular and ECM-associated features. Related aspects of tissue organisation and fibroblast responses were also identified in human SCI. Together, these findings extend cell-state descriptions of injury to a framework that connects molecular identity with spatiotemporal context.

The unified sc/scRNA-seq atlas addresses the fragmented nomenclature accompanying the expansion of SCI single-cell studies. Integration across studies and timepoints resolved 96 cellular states, while lineage-tracing information supported the distinction between resident microglia and infiltrating macrophages. Combining this reference with Visium and Xenium enabled transcriptome-wide discovery and single-cell localisation, respectively, in a longitudinal manner across SCI. This reveals spatial heterogeneity concealed by broad cell-type classifications. The integrated reference and interactive web portal allow these responses to be examined across cellular states, anatomical compartments and injury stages, supporting the interpretation of additional datasets within a common spatial framework.

At the lesion border, interferon-responsive astrocytes accumulated at 1 dpi, preceding the increase in canonical reactive astrocytes from 3 dpi. This temporal ordering suggests that the earliest stages of astrocytic border formation may involve a distinct interferon-responsive state before the emergence of more established reactive astrocyte populations. Astrocytic scar formation contributes to inflammatory containment and can support axon regeneration ^82,95^. Our findings raise the possibility that Astro_IFN represents an early component of this protective border response. Directional neighbour analysis placed these astrocytes within a glial–myeloid–vascular environment containing interferon-responsive macrophages, damage-associated microglia, scar-associated oligodendrocytes and endothelial cells. Their positioning further suggests that early astrocytic responses are closely associated with vascular and innate immune activation, although whether Astro_IFN cells initiate border formation or contribute to its subsequent organisation remains to be established.

Myeloid organisation likewise extended beyond differences in cell-state abundance. Proliferating microglia form a protective interface between infiltrating immune cells and reactive astrocytes^42^, whilst microglia and macrophages contribute to corralling and wound compaction^41^. Our analysis resolved the transcriptionally distinct populations within and around this architecture. At 7 dpi, hypoxia-associated calcium-binding macrophages and stress-adapted lipid-processing macrophages occupied the lesion centre, surrounded by a belt of proliferating and glycolytic microglia together with *Fabp5/Gpnmb*-expressing macrophages. More peripherally, DAM-like microglia and *Apoe/Trem2*-expressing macrophages formed a transition towards preserved tissue. By 28 dpi *Fabp5/Gpnmb*-high macrophages dominated the chronic core. These distributions reveal how the molecular composition of the lesion centred myeloid response changes during scar maturation.

Beyond this lesion-centred response, interferon-responsive macrophages and microglia assembled with antigen-presenting dendritic cells and T-cells in microdomains distal to the scar. This inflammatory organisation was not restricted to the compartment associated with myeloid corralling. Instead, the atlas distinguished lesion-centred and distal immune environments with different cellular composition and transcriptional signatures. Although their functional contributions remain to be established, these domains provide a framework for investigating how myeloid organisation influences injury containment and repair.

Our stromal findings build on studies defining the cellular origins and spatial heterogeneity of the fibrotic scar. GLAST-expressing perivascular cells generate scar-forming stromal cells ^61^. Subsequent lineage-tracing distinguished GLAST-expressing pericytes from perivascular fibroblasts, revealing greater contribution from pericytes in GM and perivascular fibroblasts in WM, with both populations converging towards myofibroblast states^62^. Other tracing strategies attributed scar formation predominantly to meningeal and perivascular fibroblasts rather than pericytes. Spatially distinct, centrally enriched meningeal-derived and peripheral were also characterised ^64^. These studies established that scar-forming fibroblasts differ in origin and broad location. Our analysis examines how this heterogeneity is embedded within changing combinations of immune and vascular states as the SCI lesion matures.

Specifically, we resolved a temporally ordered shift in the predominant stromal organisation of the epicentre. The *fibroblast core*, prevalent at 7 dpi, combined fibroblasts expressing fibrillar-matrix genes with stress-adapted lipid-processing macrophages and endothelial tip cells. Its enriched *Bgn*, *Fn1*, *Postn* and *Thbs2* programmes were associated with inflammatory matrix responses, adhesion and ECM deposition. Thrombospondins can engage neuronal α2δ receptors involved in synaptic organisation, while the related α2δ2 subunit acts as a developmental brake on axon growth and regeneration^96,97^. The enrichment of fibroblast-derived *Thbs2* within the injury core therefore raises the possibility that this matrix contributes to an environment favouring neuronal stabilisation over axon extension, although the relevant receptors and functional consequences after SCI remain to be established.

Additionally, vascular-associated *Col18a1* and *Anxa2* programmes suggested complementary matrix-remodelling and proteolytic responses.

At later stages the *meningeal-stromal* TM showed greater representation of vascular and perivascular populations and enrichment of Hspg2 and Nid1-associated basement-membrane programmes. The distinction therefore involved not only fibroblast transcriptional states, but also in the context of immune and vascular populations accompanying them. This temporal succession identifies changing multicellular configurations of the SCI epicentre.

Notably, fibroblast *Hspg2* expression was comparable between the two stromal environments despite differences in corresponding GP activity. The distinction between these environments was therefore not explained by fibroblast expression of this component alone. Rather the inferred programme captured a broader set of molecular associations distributed across stromal, vascular and immune populations. Together, this suggests scar maturation is involved in how matrix associated responses are organised across neighbouring cell populations, in addition to changes in fibroblast abundance and state.

Pharmacological perturbation further illustrated how stromal abundance and spatial context can change together. Epo B reduced fibroblast accumulation while increasing the neighbourhood association of remaining fibroblasts with immune populations. These observations do not establish a fibroblast immune-recruitment mechanism, but demonstrate how spatial profiling can resolve treatment-associated changes in cellular organisation alongside changes in abundance. Assessing both features may therefore provide a more complete account of how interventions alter the injured environment.

The human atlas revealed related aspects of lesion organisation alongside distinct injury-associated responses. Epicentre regions contained lipid-processing myeloid populations and fibroblasts, whereas glial populations occupied more peripheral tissue interfaces. The HSPG2-associated programme activity was enriched in meningeal and stromal environments in both species. Human epicentre fibroblasts also expressed lipid-handling and matrix-remodelling genes, including PLI2, CD36 and PLAUR, whose mouse orthologs were represented in fibroblasts occupying injury-associated TMs. This supports partially shared responses across species.

Reference mapping further distinguished the fibroblast responses within human SCI. When scored across an independent human fibroblast atlas, the *Epicentre* signature showed greatest enrichment in inflammatory myofibroblasts (F6), the *Meninges-vasculature* signature in NGFR+nerve associated fibroblasts (F5) and the *Stromal-inflammation* signature in a fibroblastic reticular cell (FRC)-like fibroblasts (F3)^75^. Shared HSPG2-associated activity does not imply a direct recapitulation of mouse fibroblast TMs and perhaps separates a shared basement-membrane molecular feature from more specialised human fibroblast responses.

The FRC-like correspondence was particularly notable because *Stromal-inflammation* fibroblasts were enriched for CXCL9, a feature also reported in disease-adapted FRC-like fibroblasts^75^. This signature occurred within a vascular and immune-containing TM that extended from meningeal-associated regions into damaged parenchyma and contained vessel-associated T cells in 5.6 month human SCI. A functional precedent for stroma participation in CNS immune organisation comes from experimental brain injury, where specialised fibroblast populations interact with lymphocytes and fibroblast-derived CSCL12 regulates their positioning and inflammatory response^94^. Our findings place an FRC-like state within a defined inflammatory TM in human SCI, identifying a candidate stromal-immune interface for further investigation.

Our study has several limitations. Spatial transcriptomics and neighbourhood analyses identify cellular distributions and molecular associations but do not establish lineage, direct communication or causal signalling. The differences between the mouse and human panels limit direct comparison of complete programmes. Human samples are limited with anatomical and spatiotemporal sampling that prevents reconstruction of the controlled temporal sequence resolved in mouse. However, this study provides a much-needed resource to allow cross-species comparison at single cell spatial resolution.

Together, this atlas connects injury-associated cell states to the tissue environments they occupy across SCI progression. The distinction between matrix-producing, vascular-associated and potentially immune interacting stromal environments places fibrotic scarring within a broader process of multicellular tissue remodelling. The integrated reference and interactive portal provide a foundation for testing how these environments influence pathology and whether their selective modulation, at appropriate stages of lesion evolution, can support repair.

## Conclusion

Together, our findings establish a tissue-level framework for understanding SCI. Injury associated cell states assemble into distinct multicellular environments that change as lesions mature. By resolving these environments across injury progression and identifying related features in human SCI, our atlas extends beyond individual cell-state classifications to reveal the evolving organisation of the injured spinal cord. This resource provides a foundation for investigating how local cellular and molecular interactions influence pathology and identifying opportunities to redirect tissue repair.

---

**Supplementary Figure 1:**
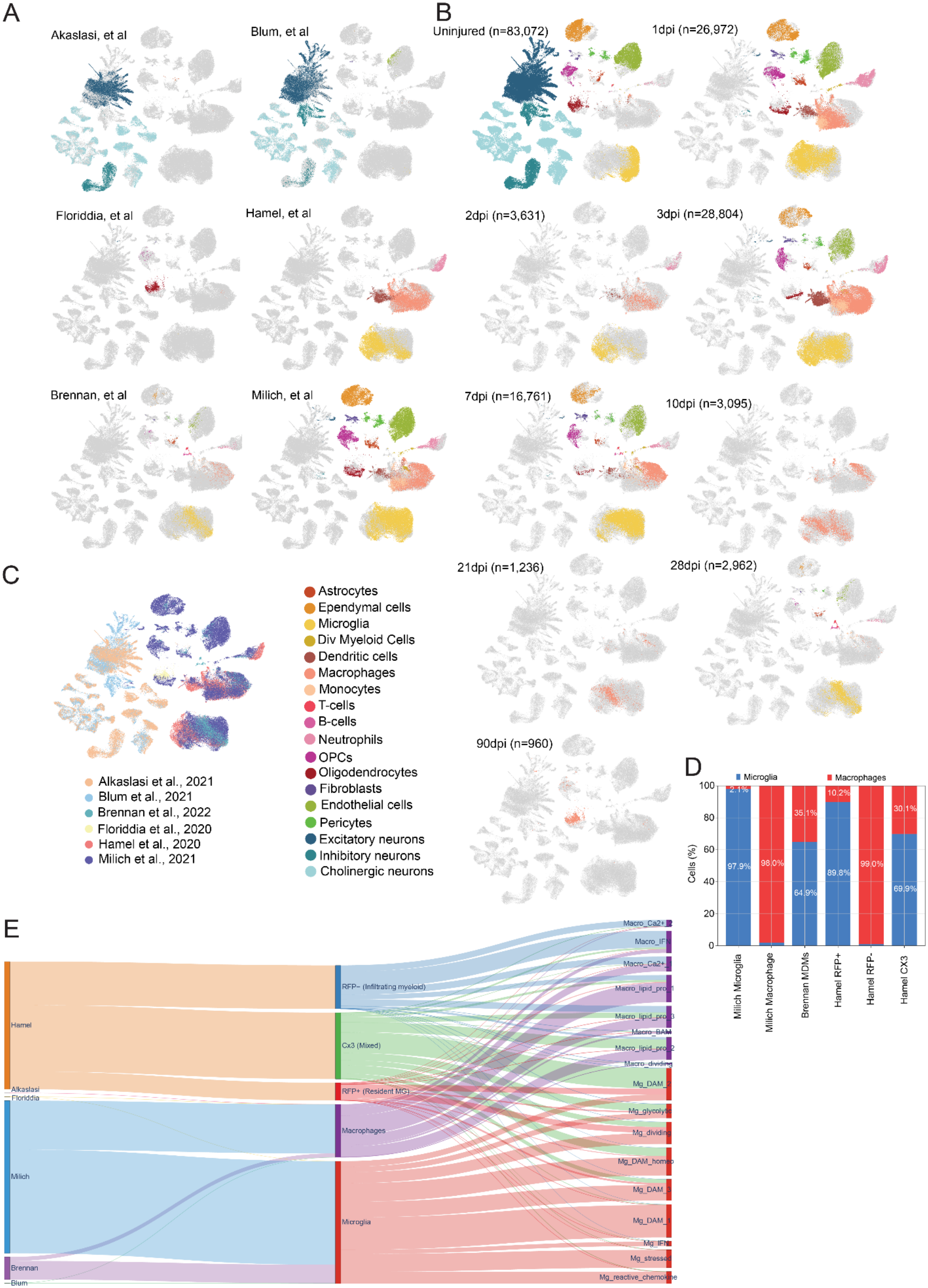
Integrated single-cell atlas. A. UMAP projections showing the distribution of cells contributed by each uninjured dataset (Alkalaski *et al*^14^ and Blum *et al*^13^ and spinal cord contusion-injury datasets (Floriddia *et al*^16^, Hamel *et al*^15^, Brennan *et al*^18^ and Milich *et al*^17^ across broad cell-type populations in the integrated atlas. In each panel, cells from the indicated study are coloured by broad cell type, with all other cells shown in grey. B. UMAP projections showing the distribution of uninjured cells and cells collected at the indicated days post-injury (dpi) across broad cell-type populations. Cells from the indicated time point are coloured by broad cell type, with all other cells shown in grey. The number of cells represented at each time point is indicated above the corresponding panel. C. UMAP projection of the complete integrated single-cell atlas, with cells coloured by harmonized broad cell-type annotation. Each point represents one cell. D. Stacked bar plot comparing the original study annotations of microglia and macrophage populations with their harmonized annotations in the integrated atlas. The Hamel *et al.* dataset used a lineage-labelling strategy to distinguish infiltrating from resident myeloid populations. E. Sankey diagram showing the annotation flow of microglia and macrophage populations from study of origin through the original study-provided cell-type annotation to the final integrated-atlas subtype annotation. For cells from Hamel et al., original cell-type labels were replaced by available fate-map classifications: RFP⁺ resident microglia, RFP⁻ infiltrating myeloid cells or Cx3 mixed cells. Only cells assigned to a final microglial or macrophage subtype are shown. Ribbon widths are proportional to cell numbers.

**Supplementary Figure 2:**
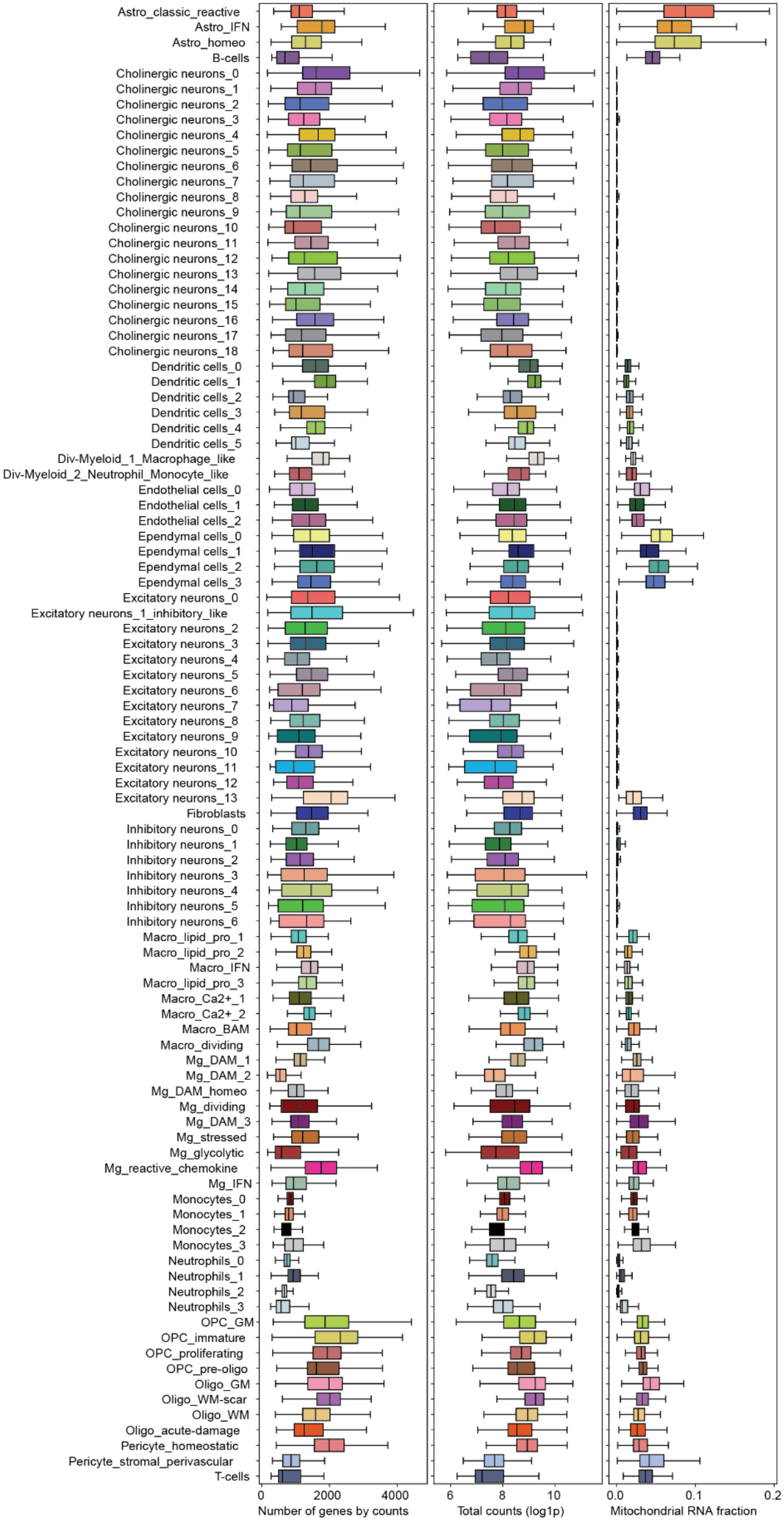
Quality-control metrics for the integrated sc-atlas. Boxplots show the distributions of the number of genes detected per cell, log1p-transformed total RNA counts and mitochondrial RNA fraction across granular cell-type annotations. Boxes represent the interquartile range, with the median indicated by the central line; whiskers extend to 1.5 times the interquartile range.

**Supplementary Figure 3:**
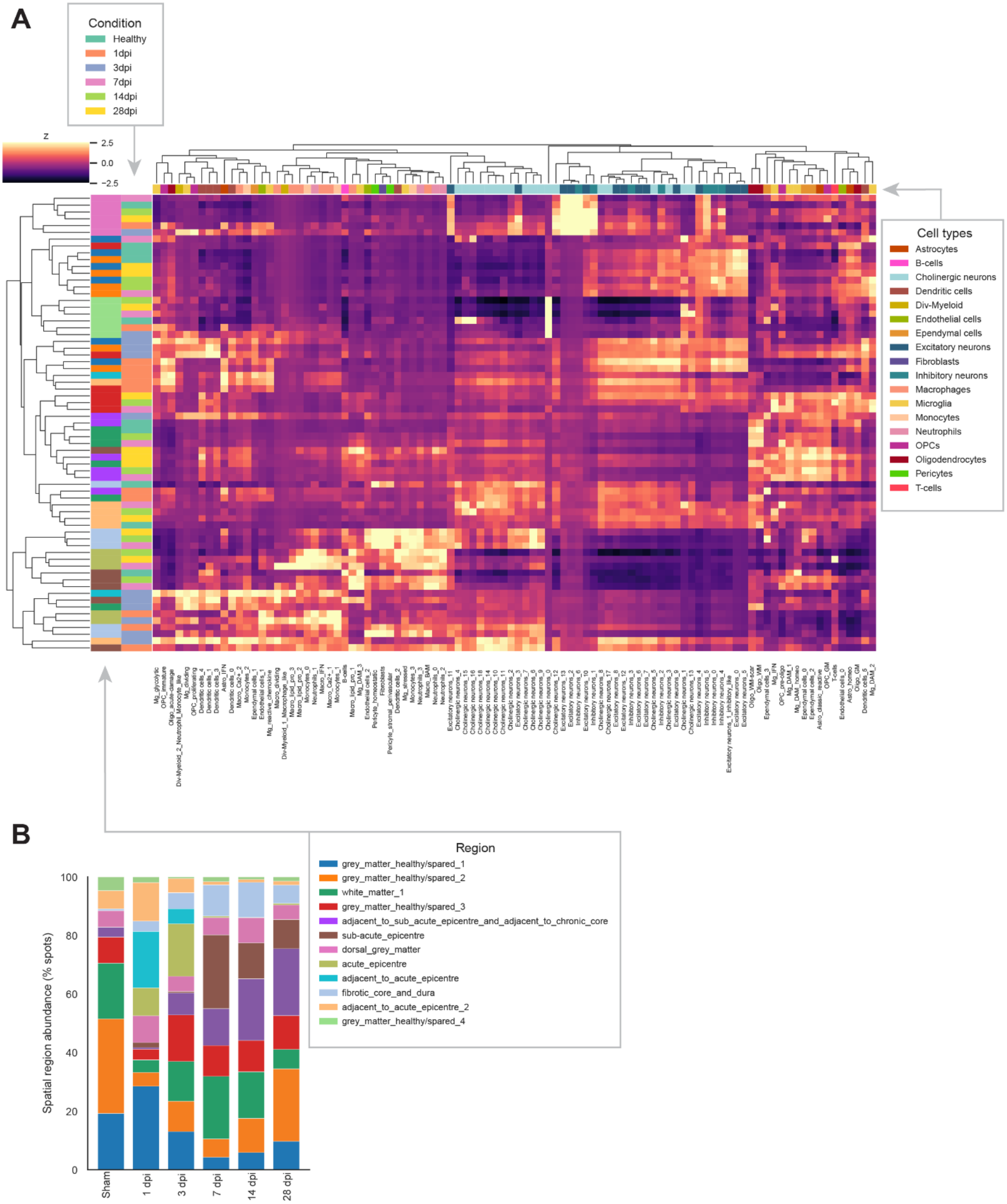
Visium and Cell2location map integrated sc-atlas to define tissue regions. A. Cell2location-inferred cell-type abundance across spatial regions and conditions. Heatmap showing the mean inferred abundance of granular cell types within each region–condition combination. Cell-type abundances were estimated using cell2location with the integrated single-cell RNA-sequencing atlas as the reference. Mean abundances were log1p-transformed and standardized separately for each cell type across region–condition combinations. Colours represent the resulting z-scores, clipped between −2.5 and 2.5; higher values indicate relative enrichment of a cell type compared with its mean abundance across regions and conditions. Rows and columns were hierarchically clustered using Euclidean distance and average linkage. Row annotation bars indicate anatomical region and condition, and the column annotation bar indicates the corresponding broad cell-type class. B. Stacked bar chart showing the relative tissue region composition across time in Sham, 1 dpi, 3 dpi, 7 dpi, 14 dpi and 28 dpi. Stacked bars show the percentage of spatial locations assigned to each spatial region at each condition or post-injury time point. Percentages were calculated independently within each time point, such that every bar sums to 100%. Colours denote spatial region assignments.

**Supplementary Figure 4:**
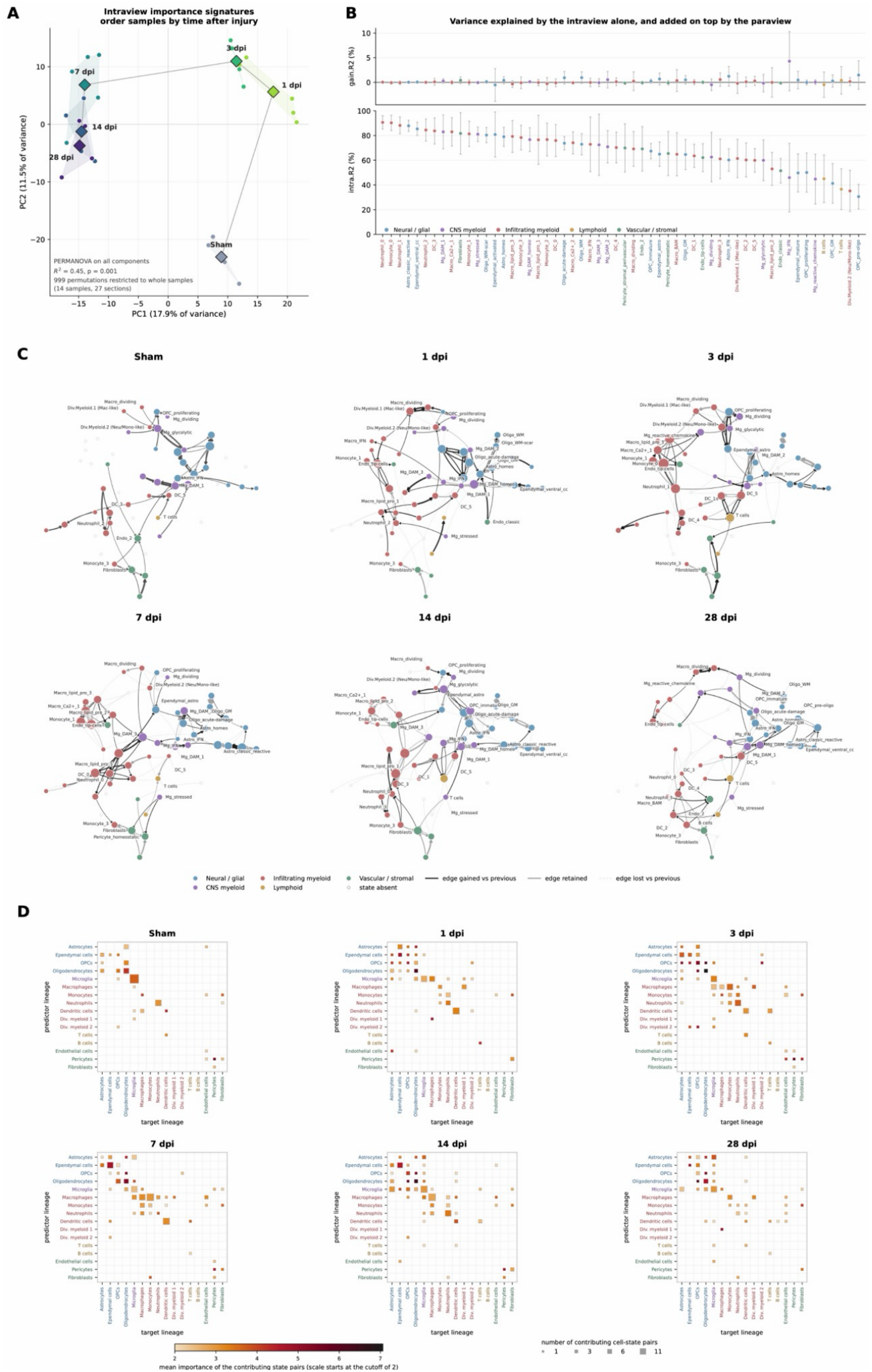
MISTy inferred cell-state spatial patterns of reorganisation over the course of spinal cord injury. MISTy models were fitted per tissue section to predict the abundance of each cell state from the abundance of all other states, using an intraview of the same spot and a paraview of the surrounding neighbourhood with a parameter equal to the mean distance between neighbouring Visium spots. A. Principal component analysis of the per-sample intraview importance signature (importances of all predictor-target pairs). Small circles are section halves, shaded polygons are the convex hull of each timepoint, and diamonds are group centroids. The grey line joins centroids in temporal order. B. Model performance per cell state, mean and standard deviation across the 27 sections, with states ordered by total explained variance. The lower portion shows the variance explained by the intraview alone. The upper portion shows the additional variance contributed by the paraview (note the change of scale). No cell state shows a paraview contribution that is consistent between samples. Marker colour denotes cell compartment throughout. C. Intraview importance networks per timepoint, with a directed edge running from predictor to target for every pair whose importance exceeds 2. All six networks share one force-directed layout, computed on their union with edges weighted by the number of timepoints in which they occur. Node size scales with degree and edge width with importance. Edges gained relative to the preceding timepoint are drawn in black, retained edges in grey, and edges lost relative to the preceding timepoint as pale dashed lines. Open circles mark cell states absent from a given timepoint. Labelled states are those carrying at least one edge between two different compartments. D. The same networks aggregated to the 16 cell lineages, rows predictors and columns targets. Square area gives the number of contributing cell-state pairs, and colour gives their mean importance on a scale (cutoff of 2). Empty cells contain no edge above the cutoff.

**Supplementary Figure 5:**
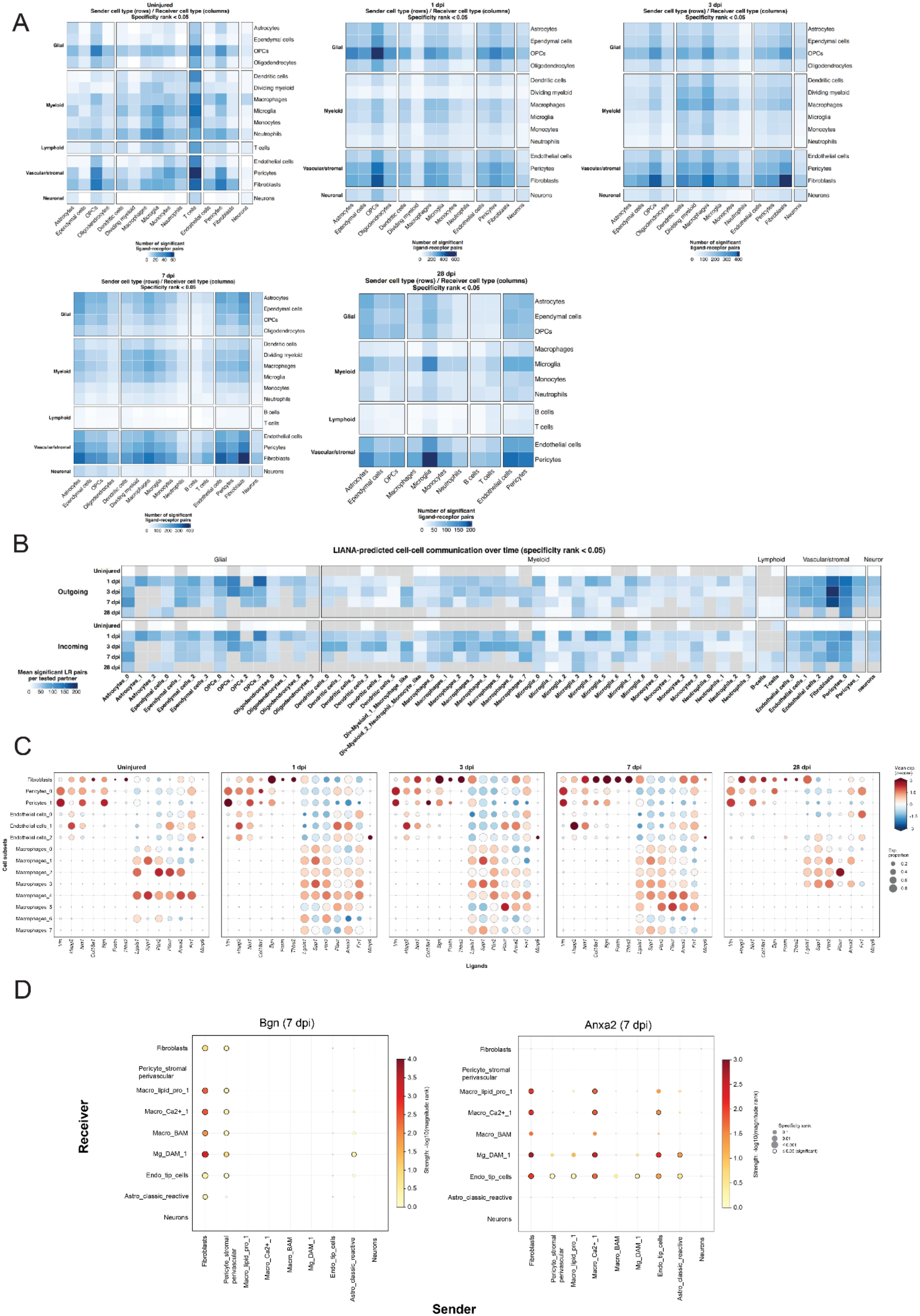
LIANA-inferred cell–cell communication across spinal cord injury time points. A. Heatmaps showing the number of significant ligand–receptor pairs between sender (rows) and receiver (columns) cell types in uninjured tissue and at 1, 3, 7 and 28 days post-injury (dpi). Fine-grained cell subsets were grouped into the indicated cell-type families. Ligand–receptor pairs with a LIANA consensus specificity rank below 0.05 were retained. Cell types without an available estimate at a given time point were omitted. B. Time-resolved summaries of outgoing (top) and incoming (bottom) interactions across fine-grained cell subsets. Rows denote time points and columns denote cell subsets, grouped by broad cell lineage. For each sender subset, outgoing values represent the mean number of significant ligand–receptor pairs across tested receiver subsets; for each receiver subset, incoming values represent the corresponding mean across tested sender subsets. Grey tiles indicate subsets that were absent or for which no LIANA estimate was available after upstream filtering. C. Dotplot of selected myeloid and stromal ligand expression across time. D. Sending and receiving cells: inferred cell-cell-interaction for Bgn and Anxa2 ligands at 7 dpi.

**Supplementary Figure 6:**
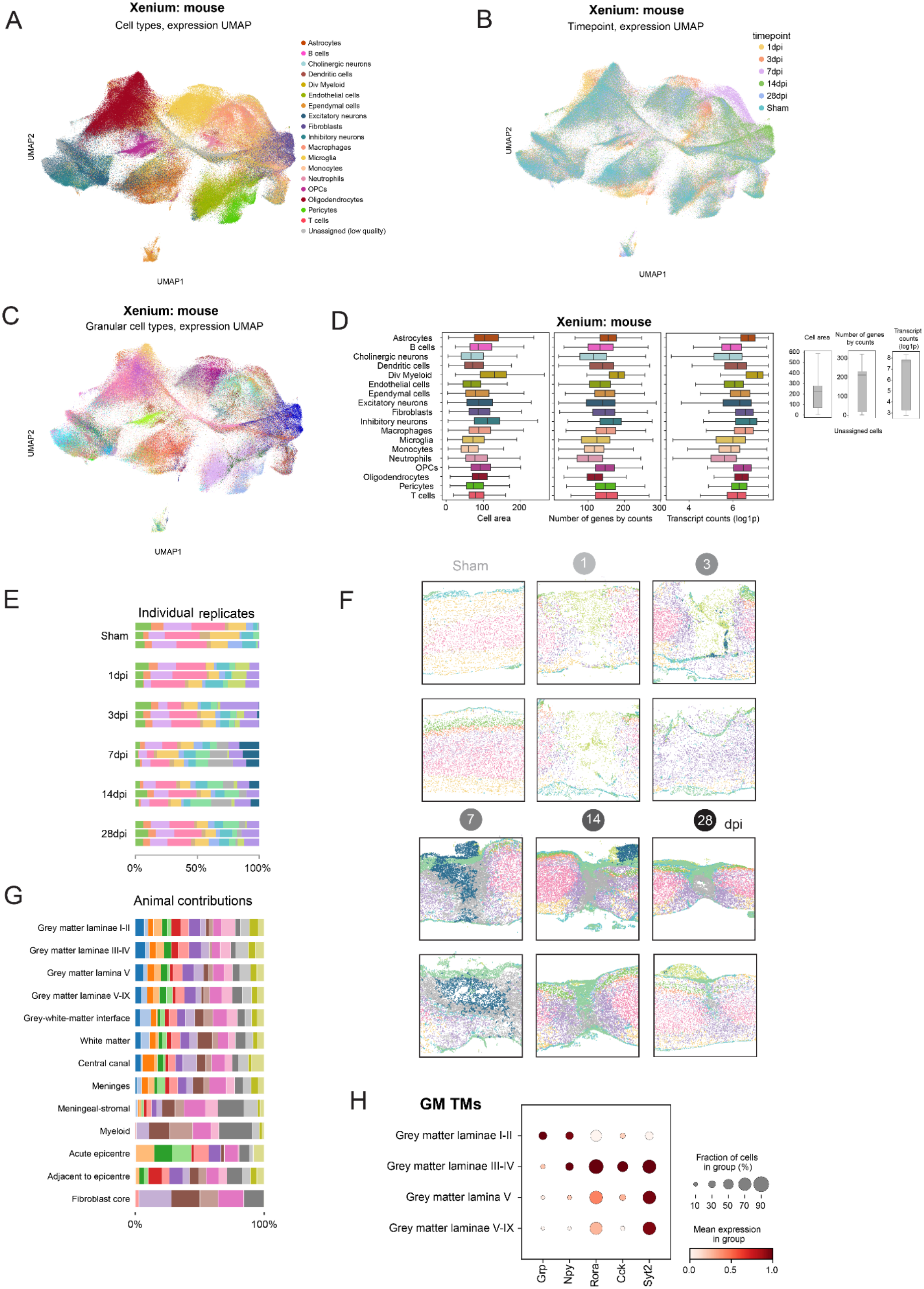
Mouse SCI Xenium QC and region composition. A. Expression-based UMAPs of Xenium cells, coloured by broad cell type (A), time point (B) and granular cell type (C). The embedding was calculated from total-count-normalized, log1p-transformed expression of all 474 measured genes. D. Xenium quality-control metrics across broad cell types. Distributions of segmented cell area (µm²), number of genes with at least one detected transcript per cell, and total transcript counts transformed as *log* (1 + *x*) are shown for each broad cell-type annotation. Boxplots indicate the median and interquartile range, with whiskers extending to 1.5 times the interquartile range. E. Relative contribution of each NicheCompass identified TM to the tissue section, individual replicates per timepoint. F. Replicate tissue section TM mapping across timepoints. G. Individual replicate animal contributions to TMs. H. Dot plot showing variance-scaled and log-transformed example neuronal subtype marker expression in GM laminae TMs in Xenium.

**Supplementary Figure 7:**
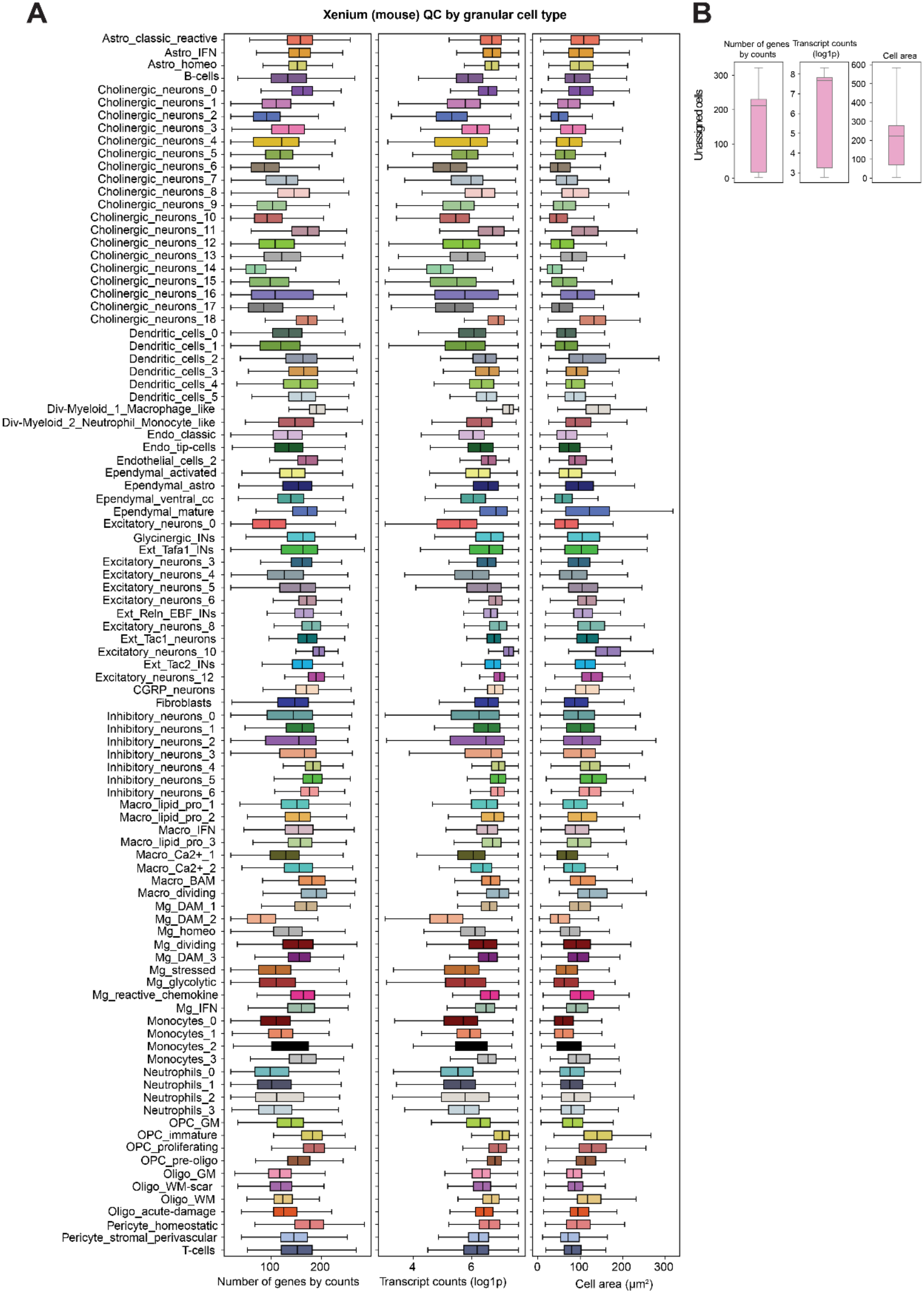
Xenium quality control metrics across granular cell types. A. Boxplots show the distributions of the number of genes detected per cell, log1p-transformed total transcript counts, and segmented cell area (µm²) across granular cell-type annotations. Boxes represent the interquartile range, with the median indicated by the central line; whiskers extend to 1.5 times the interquartile range. B. Boxplots display information above for cells which were not assigned identities.

**Supplementary Figure 8:**
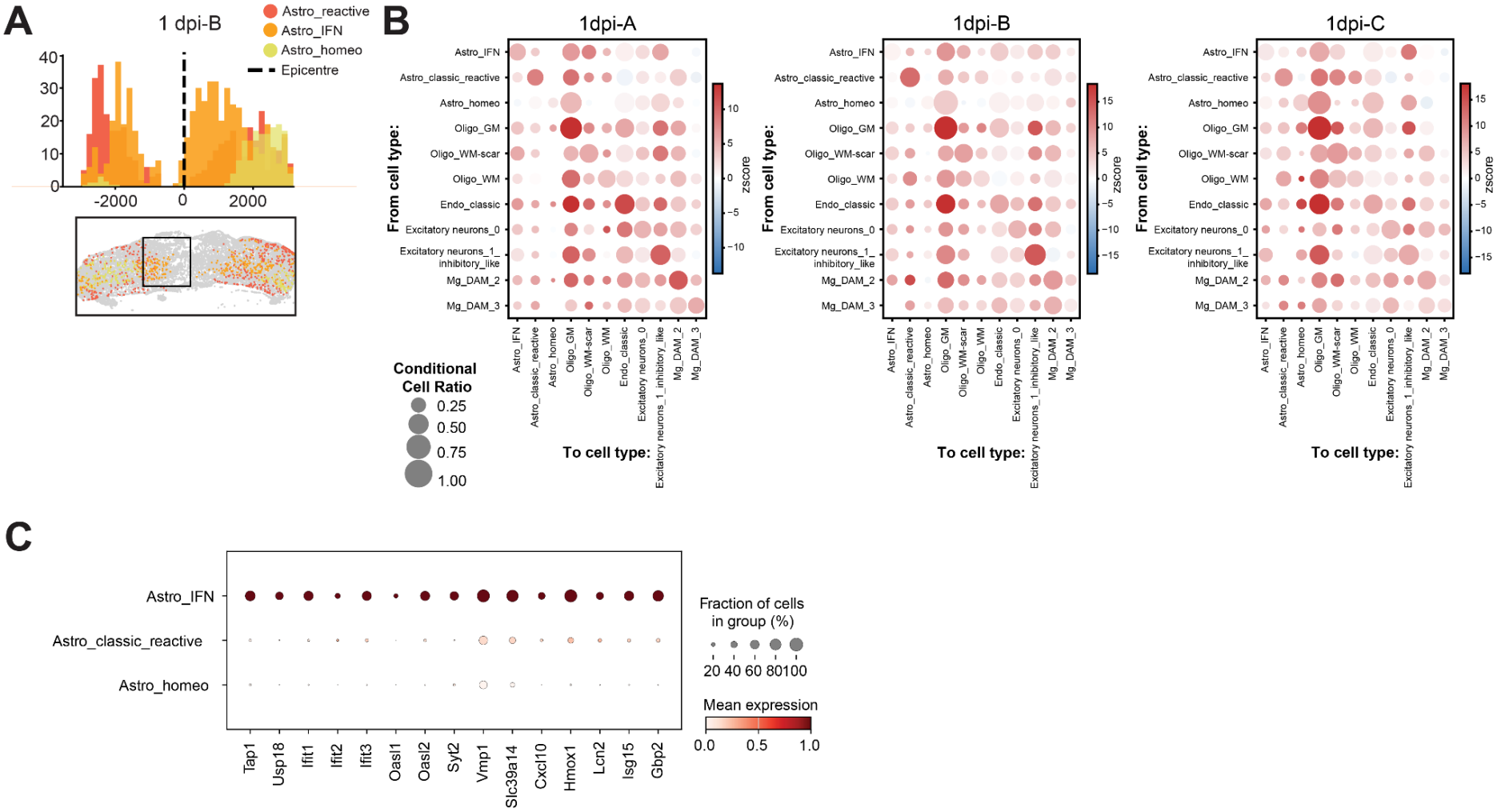
Directional neighbour preference of 1 day post-injury astrocytes in mouse spinal cord injury. A. Histogram of astrocyte cell state abundance as a function of distance (µm) on a sagittal axis to lesion epicentre (positioned at 0). Single cell spatial plot below shows the localisation of astrocyte cell states among other cell states (gray) in the matching tissue section 1 dpi-B (also shown in Figure 2). B. COZI pairwise directional neighbour preference scores (zscore) and conditional cell rate (CCR) of Astro_IFN with top significant preference score partners for three 1 dpi sections. ‘From cell type’ represents Astro_IFN being the source cell type (including self) in COZI analysis, while ‘To cell type’ indicates Astro_IFN is the target. CCR represents the proportion of source cells with minimally 1 neighbouring target cell in k=10 cell neighbourhoods per section, with higher values reflecting widespread infiltration of cell type pairs. C. Dot plot showing variance-scaled and log-transformed IFN gene expression (y-axis) in the mouse integrated sc/snRNA-seq atlas across granular astrocyte states (x-axis).

**Supplementary Figure 9:**
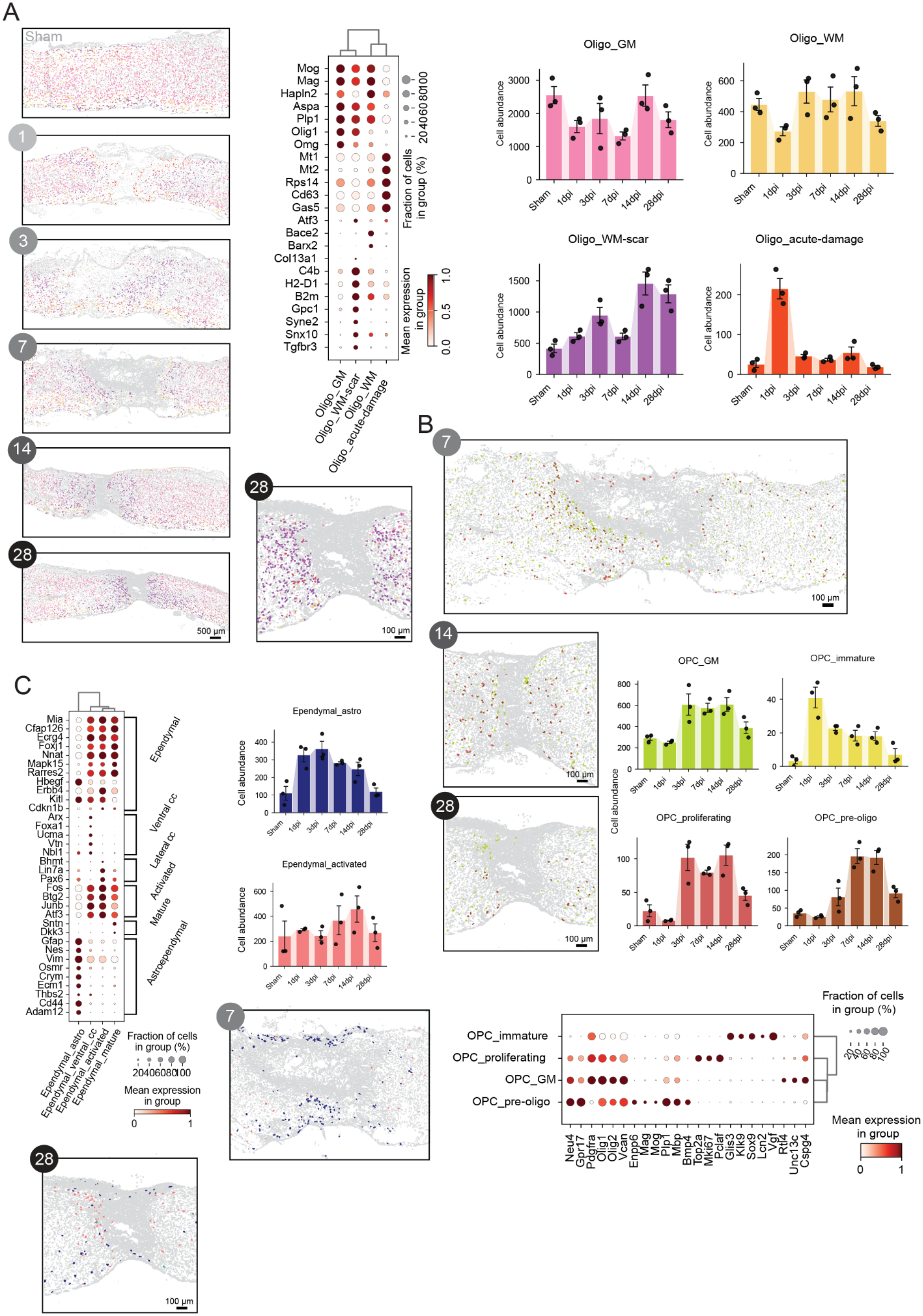
Spatial distribution of glia. A. Spatial Xenium maps showing the distribution of oligodendrocyte subtypes in sham spinal cord and at 1, 3, 7, 14 and 28 days post-injury (dpi), with a magnified view of the lesion region at 28 dpi. Dot plot showing the expression of subtype-specific marker genes. Bar plots quantify changes in the abundance of four oligodendrocyte subtypes across the injury time course. B. Spatial Xenium maps showing the distribution of oligodendrocyte precursor cell (OPC) subtypes at 7, 14 and 28 dpi. Bar plots quantify temporal changes in OPC subtype abundance, while a dot plot highlights their distinguishing transcriptional markers. C. Dot plot showing marker gene expression across ependymal cell subtypes, alongside quantification of the injury-associated *Ependymal_astro* and *Ependymal_activated* populations across time. Magnified Xenium maps at 7 and 28 dpi illustrate the spatial distribution of these populations at the lesion border. Bar plots show mean ± SEM, with individual data points representing biological replicates (n = 3 mice per time point).

**Supplementary Figure 10:**
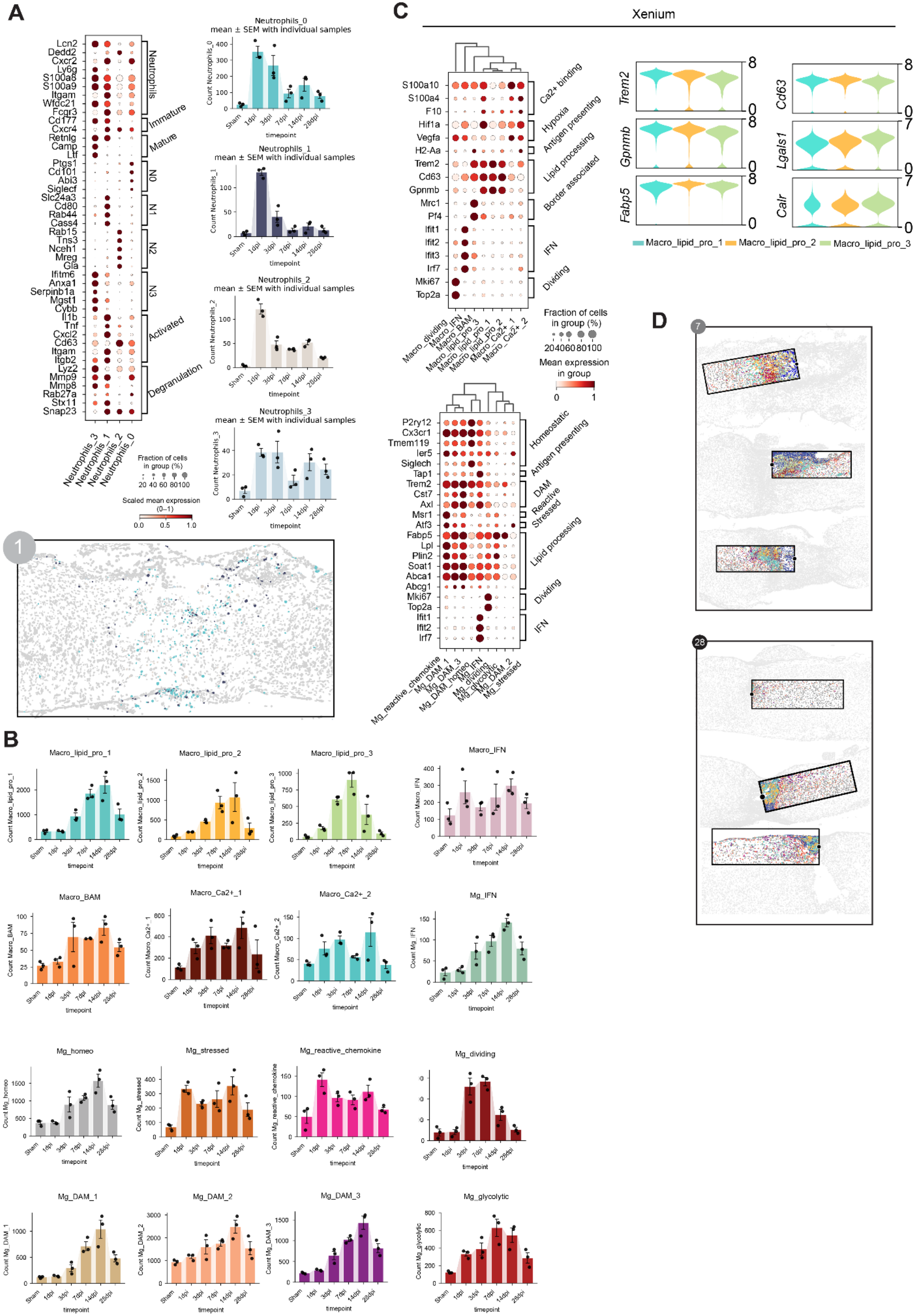
Spatial profiling of myeloid cells. A. Dot plot showing the expression of subtype-specific marker genes across neutrophil populations. Bar plots quantify changes in neutrophil subtype abundance across the injury time course, alongside spatial Xenium map illustrating their localisation at 1 dpi. B. Bar plots showing temporal changes in the abundance of individual macrophage and microglial states in sham spinal cord and at 1, 3, 7, 14 and 28 dpi. C. Dot plot showing the expression of macrophage subtype-specific marker genes measured by Xenium spatial transcriptomics. Faceted violin plots show the expression distributions of lipid-processing genes included in the Xenium gene panel across macrophage subtypes. An additional dot plot highlights marker gene expression across microglial states using Xenium-derived expression data. D. Quantification of myeloid cell composition across spatial corridors sampled as described in Fig. 3D, showing individual biological replicates (n = 3 mice per time point).

**Supplementary Figure 11:**
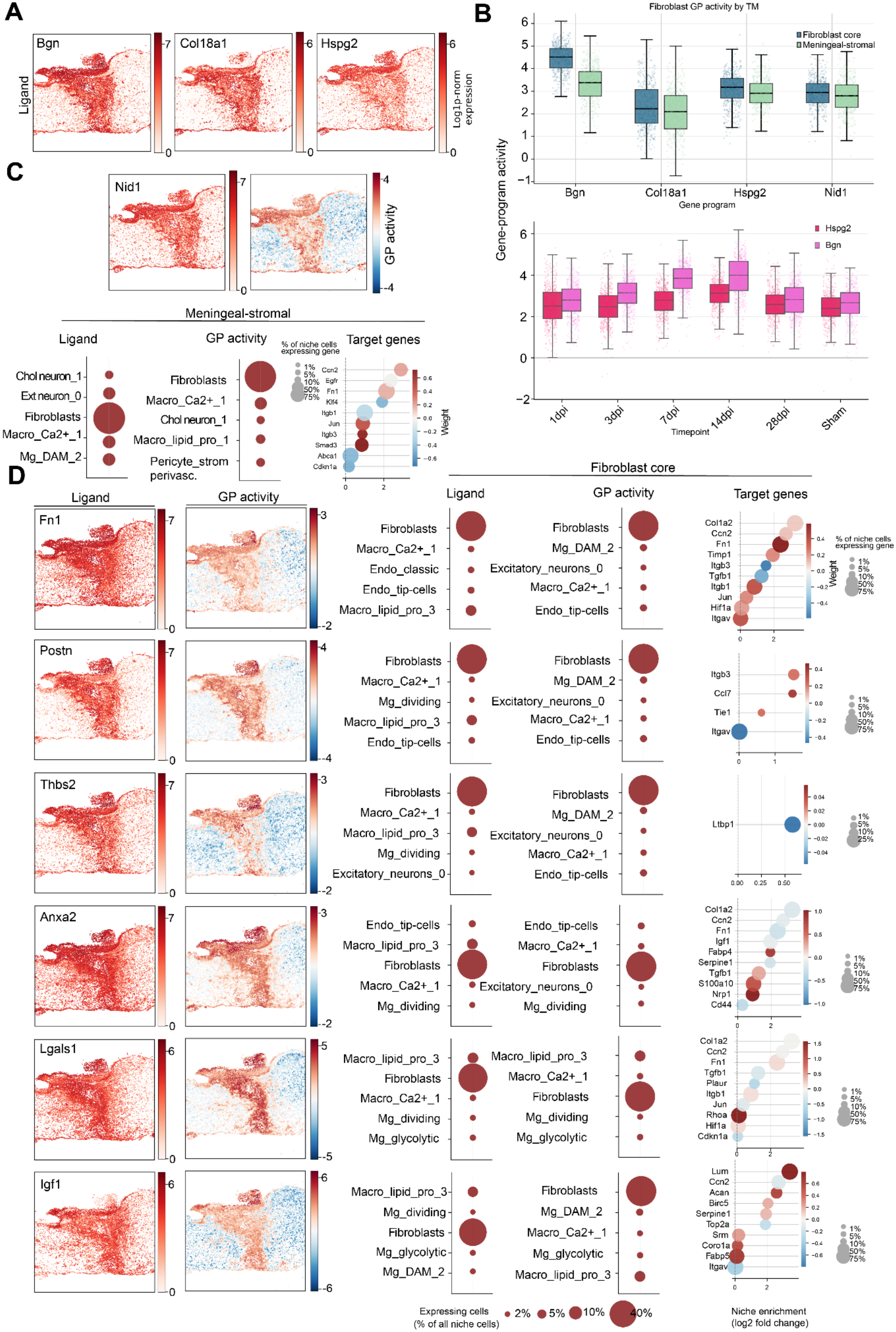
Spatial expression and activity of exemplar TM-associated gene programmes. A. Log1p-normalized spatial expression of the Figure 5 ligands Bgn, Col18a1 and Hspg2. B. Box-and-whisker plots showing fibroblast gene-programme (GP) activity across fibroblast core and meningeal-stromal TMs (top) and overall in fibroblasts (bottom). C. Characterization of the meningeal-stromal-associated gene Nid1, showing, from left to right, Nid1 ligand expression, Nid1 GP activity and expression of the associated target genes. D. Ligand expression, GP activity and associated target-gene expression for additional exemplar significant GPs identified in the fibroblast core. Cells included represent >2% abundance in the TM.

**Supplementary Figure 12:**
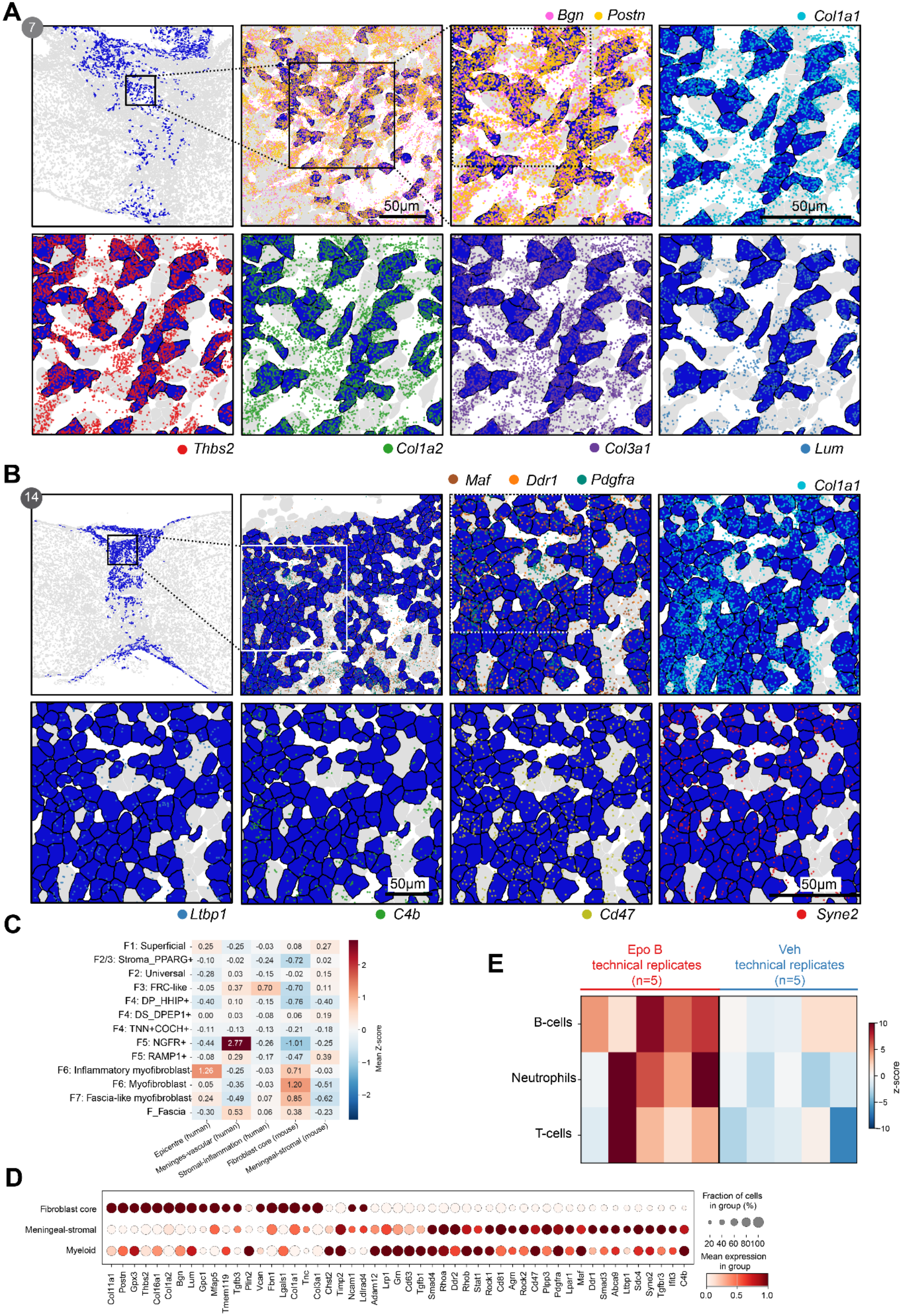
Spatial characterisation of fibroblast states and neighbourhood organisation following spinal cord injury and epothilone B treatment. A. Single cell spatial (Xenium) maps showing fibroblasts (blue) within the *fibroblast core* tissue microenvironment (TM) at 7 days post-injury (dpi), with a magnified view of the indicated region and corresponding spatial expression maps of *Bgn*, *Postn*, *Col1a1*, *Thbs2*, *Col1a2*, *Col3a1* and *Lum*. B. Single cell spatial (Xenium) maps showing fibroblasts (blue) within *meningeal–stromal* TM at 14 dpi, with a magnified view of the indicated region and corresponding spatial expression maps of *Maf*, *Ddr1*, *Pdgfra*, *Col1a1*, *Ltbp1*, *C4b*, *Cd47* and *Syne2*. C. Mean Z-scores of mouse TM fibroblast gene programs enrichment in reference atlas. D. Dot plot showing variance-scaled and log-transformed gene expression (x-axis) of mouse fibroblast DEGs across *fibroblast core*, *meningeal-stromal* and *myeloid* TMs (y-axis) from Figure 5E. E. Neighbourhood enrichment analysis of fibroblasts and immune cell populations following vehicle (Veh) or epothilone B (Epo B) treatment. Enrichment z-scores are shown for individual biological replicates.

**Supplementary Figure 13:**
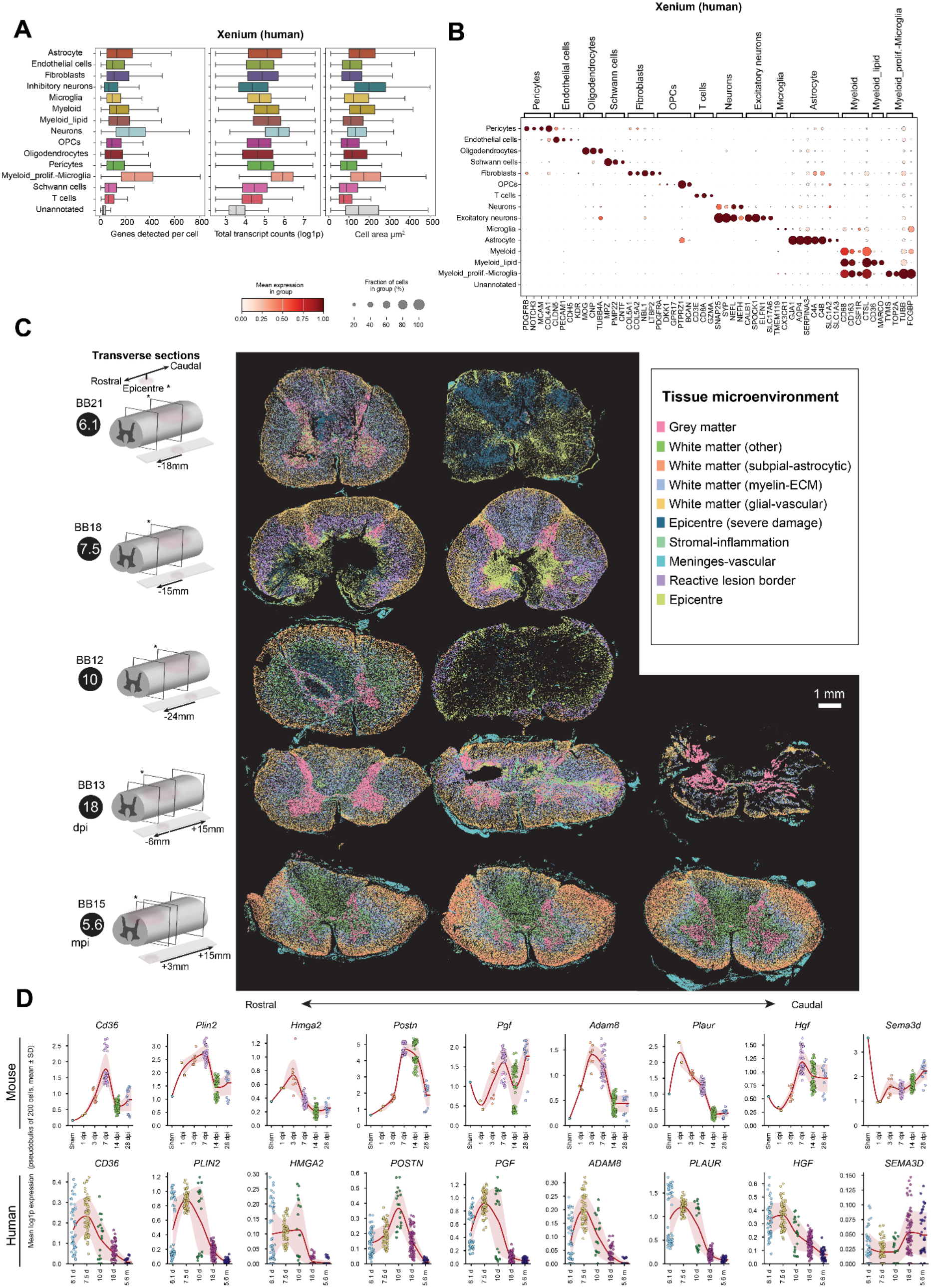
Quality control metrics across human Xenium cell annotations and dataset TM representations. A. Box plots showing metrics of human Xenium datasets shown per cell type, shown left to right: genes detected, log-transformed transcript count, and cell area (µm^2^). Gene counts (middle) were log-transformed with a pseudocount and library-size normalised. Boxes display median and 25th-75th percentile interquantile range (IQR), whiskers extend to 1.5 IQR. B. Dot plot showing variance-scaled and log-transformed gene expression (x-axis) of human Xenium marker genes across annotated cell types (y-axis). C. Detailed transverse sectioning plan (left) and spatial single cell plots of human SCI tissue micro-environments across sections (right). Spatial plots are ordered from rostral, epicentre and additionally for BB13 and BB15 caudal section. D. Scatter plots of log-transformed gene expression (x-axis) of human stromal-inflammation and epicentre TMs and their mouse orthologs, ordered by timepoints (x-axis, not to scale). Temporal gene expression is shown as polynomial-interpolated mean expression and standard deviation (SD) bands from pseudobulks (200 cells) per biological replicate.

## Methods

### Mouse and human tissue specimens

#### Animals

Forty ∼20 g female C57/BL6J mice (Charles River) were housed under a 12 h light/dark cycle with *ad libitum* access to food and water. All animal experiments were performed in accordance with the Animal Welfare Act and the guidelines of the Landesamt für Naur Umwelt und Verbrasucherschutz (LANUV) 81-02.04.2021.A370 and Landesamt für Verbraucherschutz und Ernährung NRW (LAVE) M2025-759. Methods and results are written in accordance with the ARRIVE guidelines for publishing *in vivo* research.

#### Spinal cord injury (mouse)

Perioperative analgesia (Buprenorphine, 0.1 mg/kg, delivered intraperitoneally, i.p) was administered 20 minutes prior to anaesthetic induction with isoflurane. Mice were maintained on a self-regulated heat mat (37°C). Backs of the mice were shaved and sterilised with sequential application of ethanol and iodine. Eye-ointment (Bepanthen) was applied. A skin incision was made overlying lower thoracic vertebra. Muscle was lightly retracted and a dorsal laminectomy over thoracic level 10 spinal cord was performed. A contusion injury was administered with a 1.3 mm probe set to a force of 75 kilodynes using an Infinite Horizons impactor (Precision Systems). Overlying muscle and skin were sutured and clipped respectively. Glucose (5%) and Baytril (5 mg/kg) were given post-operatively (subcutaneous, s.c). Buprenorphine (0.1 mg/kg i.p) was administered 4 - 6 h post-surgery. Meloxicam (2 mg/kg, s.c) was delivered twice daily for 3 days following surgery. Bladders were manually emptied twice daily for the duration of the experiment. Sham (uninjured) mice were treated identically, as laminectomy-only controls without contusion injury.

#### Epothilone B treatment

In one cohort of mice used for Xenium, n=5 were injected with 0.75 mg/kg Epothilone B (Epo B, ApexBio, s.c) or vehicle control (50% DMSO, s.c) at 1 dpi.

#### Tissue processing

At 1,3,7,14 or 28 dpi tissue was extracted for analysis (n=5 each timepoint for injury, n=5 for sham at 1 dpi, n=5 for 14 dpi Epo B, n=5 for 14 dpi vehicle control, **Table S5)**. Mice were deeply anaesthetised (ketamine, 100 mg/kg and xylazine, 10 mg/kg, i.p) and transcardially perfused with phosphate buffered saline (PBS). A ∼8 mm piece of spinal cord comprising the injury site was carefully dissected, embedded in Optimal Cutting Compound (OCT, Tissue Tek) and rapidly frozen in a slurry of isopentane and dry ice before transferring to -80 degrees for storage.

#### Visium ST data generation

Tissue blocks were mounted and trimmed to the appropriate depth using a cryostat (Leica, CM3050S). To assess tissue quality RNA was extracted from test sections from each sample using the RNeasy Pico Kit (Qiagen), with RIN values assessed using an Agilent Bioanalyser, indicating high RNA quality. Two 10 µm sections were taken from each mouse (n=2 mice per dpi timepoint and sham), 100 µm apart at approximately 200 µm from the central canal, to capture both grey and white matter. These were mounted on Visium chips (10X Genomics).

Libraries were generated according to the manufacturer’s instructions (Visium Spatial Gene Expression User Guide, CG000239 Rev F, 10x Genomics). Briefly, sections were fixed with cold methanol, stained with haematoxylin and eosin and imaged on a Hamamatsu NanoZoomer 2.0HT before permeabilization (15 mins), reverse transcription and cDNA synthesis using a template-switching protocol. Second-strand cDNA was liberated from the slide and dual-indexed libraries were prepared using a 10x Genomics PCR-based protocol. Sequencing was performed on the NovaSeq 6000, aiming for a minimum of 50000 read-pairs per spot, with the following sequencing format; read 1: 28 cycles, i7 index: 10 cycles, i5 index: 10 cycles and read 2: 90 cycles.

#### Xenium data generation from mouse SCI

Mouse tissue blocks (n=3 mice per timepoint and sham, n=5 for Epo B/ vehicle at 14 dpi) were mounted and trimmed to the appropriate depth using a cryostat (Leica CM 3050S). One 10 µm section was taken from each mouse, approximately 200 µm from the central canal and mounted on Xenium slides (10x Genomics 3000941). A custom mouse 480-plex panel was designed based on Visium analysis, broad cell markers identified in the scRNA-seq atlas, combined with differential subtype marker genes both from the scRNA-Seq atlas or identified by Sccellfie as highly differentially expressed between subtypes (https://pypi.org/project/scCellFie/).

Samples were processed using the Xenium v1 Sample Preparation Kit (10x Genomics 1000460) as per the manufacturer’s protocols (CG000581 for pre-treatment including fixation with formaldehyde and permeabilization with SDS and methanol, followed by CG000749 for probe hybridisation and rolling circle product generation, segmentation staining, autofluorescence quenching and nuclei counterstaining). Slides were loaded onto a Xenium Analyzer instrument for automated staining and with Decoding Reagents (10x Genomics 1000461) and Decoding Consumables (1000487) all prepared according to the manufacturer’s protocol (CG000584). Data were exported in the vendor format of ome.tif images: segmentation stain images, including DAPI (nuclei); ATP1A1, E-Cadherin, and CD45 (cell membrane boundary); 18S rRNA including (cytoplasm); alphaSMA, Vimentin (interior protein).

#### Human tissue

Human spinal cord injury (SCI) samples and neuropathology data were obtained from the International Spinal Cord Injury Biobank (ISCIB; Vancouver, Canada). The Clinical Research Ethics Board of the University of Columbia (Vancouver, Canada) granted the permission for post-mortem spinal cord acquisition and for sharing biospecimens (UBC ref: 2025-1661). The following biospecimen were used from the International Spinal Cord Injury Biobank: BB12 (86 year old male, 10 days post-injury), BB13 (79 year old male, 18 days post-injury), BB15 (74 year old male, 5.6 months post-injury), BB18 (63 year old male, 7.5 days post-injury), BB21 (46 year old male, 6.1 days post-injury) (**Table S8**).

#### Xenium data generation from human SCI

Epicentre and caudal or rostral transverse FFPE tissue samples were sectioned and distributed onto Xenium slides (10x Genomics 3000941) to minimise batch effects, at a thickness of 5µm and stored at RT in desiccant. These were then processed with the Xenium Prime workflow as per the manufacturer’s protocols: CG000580 for pretreatment including deparaffinization and decrosslinking; and CG000760 for probe hybridisation, rolling circle product generation, segmentation marker staining, autofluorescence quenching, and nuclear counterstaining. Slides were loaded onto a Xenium Analyzer for automated cyclic fluorescent labelling and imaging as per the manufacturer’s protocol CG000584, with Xenium Onboard Analysis software v4.0.1.0. Data were exported in the vendor format of ome.tif images: segmentation stain images, including DAPI (nuclei); ATP1A1, E-Cadherin, and CD45 (cell membrane boundary); 18S rRNA including (cytoplasm); alphaSMA, Vimentin (interior protein). We additionally exported h5-format cell-gene count matrices and Parquet-format cell and transcript metadata.

### Data processing

#### sc/snRNA-seq data processing and quality control

We analysed publicly available single-cell (scRNA-seq) and single-nucleus (snRNA-seq) RNA-sequencing data from mouse spinal cord injury models, obtained from the Gene Expression Omnibus (GEO) under accession codes GSE167597, GSE161621, GSE159638, GSE162610, GSE196928, and GSE128525. Raw FASTQ files were processed using STARsolo (v2.7.10a) with the mm10 (v3.0.0) pre-mRNA reference genome under default parameters. All samples were processed in GeneFull mode, including intronic reads, to ensure consistency across datasets and compatibility with snRNA-seq profiles. Cell-containing droplets were identified using the droplet-based filtering method EmptyDrops implemented in STARsolo to distinguish real cells from empty droplets. Barcodes with expression profiles inconsistent with ambient RNA are retained as true cells.

We excluded all cells that were not annotated in their original studies, except those from the Alkaslasi study (GSE167597) before low level processing. Quality control and filtering were conducted using Scanpy (v1.9.2). This involved removing nuclei/cells with total gene counts <250 and total counts UMI <500, and those with >20% of counts mapping to mitochondrial genes and >1% counts haemoglobin genes.

Cell cycle scoring was performed in Seurat CellCycleScoring based on the gene lists defined by Tirosh et al. We performed variance stabilising transformation, regression out mitochondrial, haemoglobin, and ribosomal gene percentages as well as cell cycle scores Using SCTransform (v0.3.5) method. We used that to identify 2,000 highly variable genes (HVGs) in each sample, in each study, and in the whole dataset. Finally, we considered the union of those gene sets for downstream analysis totalling 10,501 HVGs.

#### sc/snRNA-seq data integration and clustering

A total of 10,501 HVGs were used for batch integration via the scVI framework (v0.20.1). Sample identifiers were used as the batch key, and continuous covariates included the percentage of mitochondrial genes, ribosomal genes, haemoglobin genes, and study origin. The model was trained using 30 latent dimensions, 2 hidden layers, and 128 nodes per layer.

For cell type annotation, we applied ScanVI (v0.20.1) for label transfer from previously published, well-annotated reference datasets we used in this study. Labels were transferred based on the learned scVI latent representations using the same architecture as the integration model. Following model training, we constructed a nearest-neighbours graph from the scVI latent space and performed Leiden clustering. Transferred reference labels were used to annotate Leiden clusters into broad cell type categories using known marker gene expression from the reference datasets.

To further dissect cellular heterogeneity, we used the Clustree package (v0.5.1) to explore clustering resolution and identify putative cell subtypes and cell states. Each broad cell type was independently over-clustered by adjusting the resolution parameter in the Leiden algorithm. Clustree was then used to visualise cluster transitions across resolutions, enabling us to determine stable and biologically meaningful subclusters. These refined clusters were further interpreted based on expressed genes and known lineage markers.

#### Visium cell type mapping and tissue microenvironment identification

We aligned Visium spatial transcriptomic data to the mouse reference genome (mm10-2020-A, GENCODE vM23/Ensembl 98) using 10x Genomics Space Ranger software suite (version 1.2.2, 1.3.0, 1.3.1, **Table S3**). To spatially resolve fine-grained cellular states in spinal cord injury, we integrated Visium spatial transcriptomic data with the sc/snRNA-seq atlas using cell2location (v0.1)^22^. For reference signature generation, cells were assigned to subtype labels based on the combination of ScanVI-transferred cell type annotations and Leiden clustering. Low-abundance clusters were removed and genes were selected using the filter_genes function implemented in cell2location. Cell-state-specific reference signatures were estimated using the cell2location RegressionModel, using sample identity as a batch covariate. Posterior estimates of reference signatures were obtained using 1,000 posterior samples.

Each Visium slide contained two spinal cord tissue sections, which we separated computationally and analysed as independent sections. We inferred cell-state abundances using the cell2location model with section identity specified as a batch covariate, N_cells_per_location = 30 and detection_alpha = 20. Posterior distributions were estimated using 1,000 posterior samples, and posterior mean cell-state abundance estimates were used for downstream tissue microenvironment analysis and visualization of spatial cellular organisation following spinal cord injury. Tissue microenvironments were identified with BBKNN batch-aware nearest-neighbours correction of cell-state abundances using sample identity as batch covariate and metric=angular, followed by Leiden clustering with sc.tl.leiden (resolution=0.7).

#### Dissection of spatial relationship patterns with MISTy

We characterised spatial cell-type interaction patterns and spatial functional relationships between pathway activities and cell-types with MISTy (R package mistyR, version 1.99.9). MISTy ^24^ is an multiview framework for analysis of spatial omics data by identification of robust relationships within the data coming from different spatial contexts. The MISTy analyses rely on the intrinsic representation of each sample and the construction of multiple views that explicitly capture different spatial or functional contexts.

For characterising the spatial cell-type interactions, we considered the cell-type abundance inferred by cell2location as intrinsic representation of each Visium spot. To capture the broader tissue structure, in the MISTy pipeline we considered a paraview with a radius of the mean distance between Visium spots. For each Visium spot the paraview was captured by the distance weighted sum of the cell-type abundances in its surrounding. The weights are calculated by a radial basis function with a parameter equal to the chosen radius.

For characterising the spatial functional relationships between pathway activities and cell-types, we estimated the activities of 14 pathways in each Visium spot from the gene expression counts with decoupleR ^98^ (Python package decoupler, version 1.5.0) and the top responsive genes per pathway from PROGENy^99^, a curated collection of pathways and pathway responsive genes. The intrinsic representation used by MISTy remained the same as before, i.e., the cell-type abundance inferred by cell2location. To these views, we added a view capturing the estimated pathway activities per spot and another view capturing the pathway activities in the broader tissue structure surrounding each spot. In particular, for each Visium spot the pathway specific paraview was captured by the distance weighted sum of pathway activities, with a radius ( parameter) of the mean distance between neighbouring Visium spots. In both view compositions, we excluded the abundances of neuronal cells before modelling, due to their high abundance in all time points and regions, which in a pilot model obscured interactions with non-neuron cell-types.

With each one of the view compositions, a MISTy model was first trained for each sample and then also for each region of interest within each sample independently. The MISTy models estimate relationships relative to each target variable in the intrinsic view, by calculating the importances of all other variables in a view as predictors in the trained view and target specific machine learning model. For example, cell-type level interactions were estimated by predicting the abundance of each cell-type within a Visium spot from the abundances of the other cell-types within the same spot (intraview) and from the aggregated abundances in the broader tissue structure surrounding each spot (paraview). Similarly, pathway activity to cell-type interactions were estimated by predicting the cell-type abundance of each cell-type by the estimated pathway activities within the same spot (pathway intraview) and from the aggregated pathway activities in the border tissue structure surrounding each spot (pathway paraview). The importances for each interaction were standardised across all predictors for a given target. Therefore, a value of 1 represents an interaction with importance of one standard deviation above the mean importance across all predictors. For each target we also quantified the variance explained by the model trained on the intrinsic view only and the variance explained by combining the predictions from the models for all views.

The estimated relationships per sample, for both analyses, cluster well per time point, retain the structure of the dataset and point towards significant changes in structure and function per time point. To facilitate further analyses, the estimated relationships per sample were aggregated per time point and independently per region. The aggregated importances were filtered by removing relationships involving targets whose variance explained didn’t increase by combining models capturing different spatial contexts and standardised importance below 2 for the interview and 0.5 for the paraview. The remaining relationships were represented as view-specific directed (predictor to target) graphs of interactions per time point or region.

#### Cell-cell communication (CCC) analysis

We extracted scVI normalized single-cell transcriptome data from 1, 3, 7, and 28 dpi and uninjured samples. These 5 sets of transcriptomic data contain 65 ,61, 60, 35 and 87 cell subtypes, respectively. The CCC between cell subtypes at each time point was predicted using the LIANA method (Python package LIANA^23^), a framework that implements any combination from 7 ligand-receptor methods and 16 resources, and calculates the consensus of these methods based on the Robust Rank Aggregation (RRA). To avoid computational errors due to too small sizes of cells and expressed genes, before calculating CCC scores, we excluded cell types with fewer than 10 cells and those with fewer than 10% of genes expressed in a given cell type at each time point, based on the raw counts data. LIANA then aggregated interaction specificity metrics for cell subtype pairs across methods using Rank Aggregation (RRA^100^): ‘cellphone_pvals’ from CellPhoneDB^101^, ‘scaled_weight’ from Connectome^102^, ‘lr_logfc’ from log2FC^23^ , ‘spec_weight’ from NATMI^103^, ‘cellchat_pvals’ from CellChat^104^. RRA ranks the specificity scores for each ligand-receptor method, and assigns p-values to ligand-receptor pairs to demonstrate how much better its position in the ranked list is than it would be expected to be under the null hypothesis (uniform distribution). The P-value was adjusted by Bonferroni correction. For each pair cell subtypes, the specificity ranking scores of LR pairs that exhibited significance (p-value of the consensus specificity rank < 0.05) at least once at each time point are visualised on the heatmap.

#### Mouse Xenium data processing, quality control and cell type label transfer

We used default on-instrument multi-model stain segmentation (Xenium Onboard Analyser v3.0.0.15) after manually inspecting that gene panel cell type markers had minimal co-expression, and converted to SpatialData Zarr format ^105^ (version 0.5.0) for downstream analysis and visualization. Cells were retained if they had between 15 transcripts and 4094 (99.9% quantile across slides, to exclude outliers), filtering the dataset from 485,640 cells to 478,231 cells (**Table S6**).

We transferred integrated sc/snRNA-seq atlas granular cell type (n=96) labels to Xenium cells with DOT ^25^ (version 0.2). DOT is an optimal-transport algorithm designed to transfer cell type labels from reference scRNA-seq to spatial transcriptomic cells while satisfying multiple objectives: similarity of expression profiles, similarity of the distribution of cell states for each cell type, similarity of the distributions of the expression of individual genes, the local spatial relationship between cells and the similarity of the abundance of cell types.

Reference scRNA-seq cells were each represented by top 9000 HVGs, and reference cell types were each sub-clustered (“subcluster_size”=6) to capture heterogeneous states within each cell type. The abundance weight was set to 0.9 to better align cell-type proportions in Xenium with those in the reference dataset, while other parameters were left at their default values. Finally, the most probable granular cell type labels were transferred to Xenium cells. We excluded 12,409 cells annotated by DOT as “Unassigned (low quality)” for downstream analyses and visualization.

#### Mouse Xenium tissue microenvironment analysis

We inferred tissue microenvironments in Xenium with NicheCompass^49^ (version 0.1.2). NicheCompass uses a graph neural network to simultaneously model gene expression in each cell and its neighbourhood, with prior-knowledge gene programs, to generate an embedding of “niches” or tissue microenvironments defined as spatially co-localised cell populations with coordinated gene activities.

We trained NicheCompass on all slides simultaneously, with slide identity as batch covariate, and an intra-section KNN graph of k=4 to define the cells’ spatial neighbourhood. We used default mouse OmniPath, NicheNet and MEBOCOST prior gene program and ligand-receptor annotations. Model training was performed for 400 epochs or until early convergence with GATv2Conv encoder, cat_covariates_embeds_nums=30 and edge_batch_size=4096, learning rate of 0.001, and default values for other parameters.

Next, the NicheCompass latent representation was used to construct nearest-neighbours graph (“sc.pp.neighbours”, “n_neighbours”=50, “n_pcs”=50), compute UMAP embeddings (“sc.tl.umap”) and Leiden clustering (“sc.tl.leiden”, “resolution”=0.6) to 13 clusters. We manually annotated clusters as tissue environments by their dominant spatial localisation and cell type composition.

Differential GP activity between niches was assessed using the NicheCompass differential GP test, with GPs exceeding an absolute log Bayes factor threshold of 2.3 considered significantly associated with a niche. All significant GPs were evaluated, and GPs selected for detailed downstream analysis were prioritised based on both the strength of their differential association and clear spatial localisation of GP activity to the corresponding niche.

#### Mouse Xenium cell-cell co-localisation analysis

We applied COZI^34^ (version 0.1.1) to infer cell type interactions of interferon-responsive astrocytes (Astro_IFN) upon injury through directional neighbour preference analysis. COZI calculates (1) neighbour preference (NEP) Z-scores with conditional normalization between cell type pairs to distinguish directionality, and (2) conditional cell ratios (CCR) to distinguish between local enrichment versus widespread tissue infiltration (scaled 0-1).

We ran COZI on 1 day post-injury Xenium slides individually, computing NEP Z-scores of all pairwise granular cell type (n=96) combinations using a KNN-neighbourhood (“run_cozi” with “n_neighbours=10” and “n_permutations”=300), and we followed author instructions to divide COZI scores by the square root of number of cells per slide. We prioritized neighbouring cell types across 1 day post-injury slides (**Figure S8**) by ranking CCR and Z-scores. Bidirectional Astro_IFN results with prioritized cell types were plotted as dot plots coloured by Z-score (clipped at 10 to reduce outliers) and size scaled by CCR.

#### Mouse Xenium pseudobulk differential expression analysis

DEGs between “Fibroblast core” and "Meningeal-stromal” tissue microenvironment fibroblasts were identified with Decoupler^98^ (Python, version 2.1.1), and implemented in pyDESeq2 (v0.5.2) as Wald test without additional covariates. Fibroblast (n=24,464) gene expression was pseudobulked per slide by sum-aggregating counts (“decoupler.pp.pseudobulk”), which included internal size-factor normalization. Pseudobulks were additionally filtered (“decoupler.pp.filter_samples”, “min_cells”=10, “min_counts”=1000), and low-expressed genes were filtered by expression (“decoupler.pp.filter_by_expr”, “min_count”=500, “min_total_count”=100, “large_n”=4, “min_prop”=0.5) and proportion (“decoupler.pp.filter_by_prop”, “min_prop”=0.5, “min_smpls”=8). Pseudobulks were contrasted between *Meningeal-stromal* (13,639 cells) and *Fibroblast core* (10,825 cells) for statistical testing, DEGs were significant at Benjamini-Hochberg adjusted P-value < 0.05 and |log_2_(fold-change)| ≥ 0.5.

#### Mouse Xenium neighbourhood enrichment analysis analysis

We assessed spatial co-localisation of mouse Xenium coarse cell types between 14 dpi Epo B and Veh-treated mice with Squidpy^106^, version 1.6.5). Analysis was restricted to Epo B (5 sections, 145,588 cells) and Veh (5 sections, 154,701 cells) slides (**Table S5**). We constructed slide-specific spatial neighbour graphs from cell centroid coordinates by Delaunay triangulation ("squidpy.gr.spatial_neighbors" function, parameters: "coord_type"="generic", "delaunay"=True). Next, neighbourhood enrichment Z-scores were computed for all pairwise cell type combinations against a label-permutation null distribution ("squidpy.gr.nhood_enrichment" function, parameters: "n_perms"=1000, "seed"=42). Fibroblast-centred Z-scores were plotted in a heatmap per slide, with Z-scores clipped at ±10, and |Z| ≥ 1.96 marked as significant. Unassigned cell types cells were kept in the graph but left out of visualisation.

We tested treatment effects across replicates by repeating per-slide analysis with a KNN graph ("n_neighs"=6, "coord_type"="generic"), and then compared Epo B and Veh Z-scores from fibroblasts against other cell types with a two-sided Mann-Whitney U test (SciPy function "scipy.stats.mannwhitneyu", parameters: "alternative"="two-sided", "method"="auto", version 1.15.3). P-values were corrected with the Benjamini-Hochberg method ("statsmodels.stats.multitest.multipletests" function, parameter: "method"="fdr_bh", version 0.14.6) across the 19 tested fibroblast-cell type interactions. Finally, we computed pooled treatment-level enrichment scores by constructing spatial neighbour graphs constructed ("n_neighs"=6) per slide and default 1000 permutations. The difference in Epo B and Veh Z-scores were visualised in a heatmap.

#### Human Xenium data processing, quality control and cell state annotation

We replaced default on-instrument multi-model stain segmentation (Xenium Onboard Analyser v4.0.1.0) with Proseg cell segmentation^77^ (version 3.1.0) to address observed spurious co-expression and transcript misassignment. We generated vendor format data bundles with Xenium Ranger (v.4.0.1.1, “import-segmentation”) to obtain Parquet format Proseg cell boundaries, and converted to SpatialData Zarr format^105^ (version 0.5.0) for downstream analysis and visualization.

Cell and segmentation metrics were quantified with SegTraQ (version 0.0.4) per Xenium slide. Cells were retained if they contained between 10-2000 transcripts, and had a segmented cell area between 10-500µm^2^, filtering the dataset from 925,521 cells to 854,165 cells (**Table S9**).

We additionally corrected for sample batch effects and addressed technical sources of noise and bias with ResolVI^78^ to obtain a corrected low-dimensional representation of Xenium gene expression, with sample identity as batch covariate. Model training used 2000 HVGs (“sc.pp.highly_variable_genes” with “flavor”=”seurat_v3” and sample identify as batch covariate), and 40 latent dimensions, 2 hidden layers with 128 units each, and negative binomial gene likelihood and gene-wise dispersion, dropout_rate=0.1, and 100 epochs or until early convergence. Corrected gene expression counts for visualization were computed as the posterior median with ResolVI (“model.sample_posterior”) and then normalised (“scanpy.pp.normalize_total”) and ln(x+1) transformed (“scanpy.pp.log1p”).

Next, the ResolVI latent representation was used to construct a k=15 nearest-neighbours graph (“sc.pp.neighbours”, default parameters), compute UMAP embeddings (“sc.tl.umap”) and Leiden clustering at multiple resolutions (ranging from 0.5 - 1.4, with “sc.tl.leiden”). We identified and manually annotated 15 clusters that corresponded to major neuronal, glial, vasculature, myeloid and immune cell states, and one ambiguous class of 86,310 epicentre cells with strongest injury phenotype which we named “Unassigned” and excluded for downstream analyses.

#### Human Xenium tissue microenvironment analysis

We trained NicheCompass (version 0.1.2) to model human tissue microenvironments (“niches” in this model) on all slides simultaneously, with slide identity as batch covariate, a k=4 intra-section KNN graph, and top 3000 batch-aware HVGs to reduce computational complexity. We used default human OmniPath, NicheNet and MEBOCOST prior gene program and ligand-receptor annotations. Model training consisted of 400 epochs or until early convergence with GATv2Conv encoder, “cat_covariates_embeds_nums”=30 and “edge_batch_size”=2048, “learning_rate”=0.001. We repeated Leiden clustering on the Compass latent representation (resolutions 0.1-1.2 at 0.1 intervals), and selected “resolution”=0.5 to obtain 10 clusters with balanced cell state composition and interpretable environments corresponding to grey/white matter or injury response.

#### Human Xenium pseudobulk differential expression analysis

TM-specific DEGs for human astrocyte and fibroblast cell states were identified with pseudobulk differential expression analysis. Raw counts were summed per patient and TM with decoupler-py^98^ (https://github.com/scverse/decoupler, v2.1.1). Low-expressed genes were filtered (“decoupler.pp.filter_by_expr”, “min_count”=5, “min_total_count”=10, “large_n”=3, “min_prop”=0.5). Pseudobulks with fewer than 100 cells were excluded. TMs were compared pairwise with pyDESeq2 (version 0.5.2) Wald tests with TM as the only design factor. Genes with Benjamini-Hochberg adjusted P-value < 0.05 and |log2(fold-change)| > 1 were considered significant.

Fibroblasts were compared between three TMs: epicentre, meninges-vascular, and stromal inflammation. Minimal pseudobulk cell size discarded patient DE9 from analysis. Gene filtering was applied once, leaving 3,933 genes. Stromal-inflammation and meninges-fibroblasts returned no significant DEGs and were therefore not reported.

Astrocytes were compared between three TMs: reactive lesion border, white matter (merged four individual TMs), and stromal-inflammation. Genes were filtered separately for each comparison, leaving 3,151–4,113 genes per test (**Tables S10-14**).

We visualised DEGs in a heatmap per cell type, and displayed gene-specific inter-niche Z-scores and applied hierarchical clustering. First, DESeq2-normalized pseudobulk counts were ln(x+1)-transformed and Z-scored per gene against the mean and standard deviation of pseudobulks from other TMs (inter-niche Z-scores). Second, genes were ordered by Ward hierarchical clustering on ln(x+1)-transformed pseudobulk counts. We highlighted DEGs ranked by log2 fold-change and selected both 10 most up-regulated and 10 most down-regulated genes for visualization. For fibroblasts, the union over comparisons yielded 35 DEGs and individually significant fibroblasts markers PGF and SEMA7A were included. For astrocytes, the union over comparisons yielded 40 DEGs and we applied a conservative correction for potential segmentation artefacts. By excluding genes at 2-fold higher detection rates outside astrocytes or 4-fold higher mean expression outside astrocytes, we removed genes with known neuronal or immune transcription (CCL8, GPR88, INA, KCNA4, KCNA5, NEFL, OTOF, SCN8A, STMN2, SV2C, TXK, USP6 and VIPR2) and retained 27 astrocyte DEGs.

#### Analysis of mouse and human TM-specific fibroblast gene programs

Human fibroblast gene programs (GPs) were constructed from DEGs (P-value < 0.05, log2(fold-change), see “Human Xenium pseudobulk differential expression analysis”) with top 20 largest positive and top 20 largest negative fold-changes. Genes were assigned their enriched TMs, fibroblast marker genes PGF and SEMA7A (significant DEGs) were appended to epicentre GP, resulting in *epicentre* (n=37), *meninges-vascular* (n=20) and *stromal-inflammation* (n=20) GPs.

Mouse *fibroblast-core* and *meningeal-stromal* GPs comprised 24 and 18 fibroblast DEGs respectively (**Table S7)**, see “Mouse Xenium pseudobulk differential expression analysis”). Genes were mapped to human orthologs with Ensembl BioMart (release 116; GRCm39 to GRCh38) queried with pybiomart (v0.2.0), using one-to-one orthologs where available and otherwise the first ortholog listed.

We scored human and mouse GPs against reference human fibroblasts ^75^. Gene set scoring strategies, e.g. Scanpy ‘score_genes’, are biased by gene set size and expression level, and GPs cannot directly be compared. We therefore calculated standardized GP Z-scores across reference cells in five steps. (1) Raw counts were normalized to the median library size and ln(x+1)-transformed. (2) Genes detected in <0.1% of cells were discarded. (3) Each gene was standardized across cells, and absolute Z-scores were clipped at 10. (4) Gene Z-scores were averaged per GP. (5) GP scores were re-standardized across cells with μ = 0 and σ = 1. GP with fewer than three remaining genes were not scored. A per-cell GP Z-score therefore represented the difference, in standard deviations, between that cell’s GP expression and the reference average.

We analysed two reference datasets: reference human fibroblasts (357,276 cells and 36,601 genes), and human Xenium fibroblasts (51,703 cells and 5,001 genes). In Xenium data, genes detected in ≤0.1% of fibroblasts in at least one TM were discarded. To compare GPs with reference fibroblasts, we averaged per-cell Z-scores cell type labels from Steele et al. and visualised Z-scores per cell type as a heatmap (**Figure 7E**, **S12C**).

Nine human fibroblast DEGs from *epicentre* (CD36, PLIN2, HMGA2, POSTN, PGF, ADAM8, PLAUR and HGF) and *stromal-inflammation* (SEMA3D) were mapped to orthologs on the mouse 474-plex Xenium panel with Ensembl one-to-orthologs (see above). Temporal trends were assessed from pseudobulk expression (sum-aggregated counts, 200 randomized cells each) in n=142 mouse and n=252 human pseudobulks, with remaining cells discarded. Temporal gene expression was visualised in scatter plots with pseudobulk expression (y-axis) sorted by timepoints (x-axis) with fitted trend lines (piecewise cubic Hermite interpolating polynomials, SciPy function PchipInterpolator, v1.15.3) and standard deviations bands through the timepoint mean (**Figure S13C**).

## Data and code availability

The processed spatial cell atlassing datasets can be explored on our interactive web portal: https://www.sciatlas.org/. The ST datasets will be deposited on the BioImage Archive. The data analysis scripts and notebooks to produce the figures in the manuscript are available here: https://github.com/BayraktarLab/sci-atlas.

## Acknowledgements

We thank the human biospecimen donors and the International Spinal Cord Injury Biobank for providing samples (UBC ref: 2025-1661) and Zahra Samadi-Bahrami for technical expertise. We thank the DZNE Animal Research Facility for mouse husbandry, Jessica Benner and the Cellular Genomics Wet Lab support for technical assistance. We thank Guillaume Heger, Jordan Squair, Elvira Maas and Melania Capasso for insightful discussion, and Annika Vohn, Kai Faehrmann and Andreas Husch for comments on the manuscript.

O.A.B. was funded by the Wellcome Trust Grant institutional grants to the Wellcome Sanger Institute (206194 and 220540/Z/20/A) and the International Spinal Research Trust. F.B. is supported by the Deutsches Zentrum für Neurodegenerative Erkrankungen (DZNE), the International Foundation for Research in Paraplegia, Wings for Life, ERANET AXON REPAIR, ERANET RATER SCI and Chan-Zuckerberg Initiative (CZI). F.B. is also funded by the Deutsche Forschungsgemeinschaft (DFG, German Research Foundation) – Project-ID 227953431 – SFB 1089, SFB 1158, SFB 1690 as well as RTG 3151 and SPP 2395. F.B. is a member of the excellence cluster ImmunoSensation2 (EXC2151–390873048) and the iBehave NRW network. F.B. is a recipient of the Roger de Spoelberch Prize.

## Author contributions

### Conception

E.R.B., F.B. and O.A.B. conceived the project.

### Data Generation

E.R.B. generated mouse tissue samples aided by S.S., E.T., Z.K. and performed Xenium probe selection, aided by Y.D and K.Ro. A.V and B.K.K provided human samples.

### Analysis/Interpretation

E.R.B., Y.D., K.Ra. analysed and interpreted sc/snRNA-Seq, Visium and Xenium data. Y.D. performed sc/snRNA-Seq atlas integration and Visium spatial deconvolution aided by J.T.H.L. R.K.S. performed manual Xenium annotation (mouse) to validate spatial and CCI analysis by J.T. and C.L. K.Ra. performed NicheCompass analysis, Xenium segmentation, differential gene expression and spatial colocalisation analysis. L.J. performed neighborhood enrichment and human Xenium ResolVI analysis and annotation.

### Web portal generation

R.P. and M.P. developed SCI-atlas web portal.

### Supervision

J.S-R and J.T supervised Visium spatial colocalisation analysis. *Primary supervision and funding acquisition:* F.B. and O.A.B. supervised the project. *Manuscript preparation:* E.R.B., K.Ra., Y.D. F.B. and O.A.B. wrote the manuscript.

